# ReporterNet reveals sequence features underlying reporter assay differences and regulatory variant effects

**DOI:** 10.64898/2026.12.09.772770

**Authors:** Ziwei Chen, Anshul Kundaje

## Abstract

High-throughput reporter assays measure the regulatory activity of DNA sequences, yet different assay designs often yield divergent readouts for the same sequence. We developed ReporterNet, an interpretable convolutional neural network, to identify the sequence features underlying these differences across four K562 datasets: episomal massively parallel reporter assay (MPRA), lentiviral MPRA, whole-genome self-transcribing active regulatory region sequencing (STARR-seq), and ATAC-STARR-seq. Models trained separately on each assay accurately predicted reporter activity and agreed more closely across overlapping genomic regions for most assay pairs than the experimental measurements themselves, yet model interpretation revealed distinct motif preferences. Upstream-insert MPRA models emphasized promoter-associated motifs, whereas 3′-UTR STARR-seq models recovered more repression-associated motifs and stronger contributions from factors binding downstream of transcription start sites. Although MPRA models closely matched ChromBPNet chromatin accessibility models in motif recovery and effect sizes, accessibility models achieved stronger enrichment for fine-mapped red blood cell trait variants among top-scoring predictions than MPRA models, which in turn outperformed STARR-seq models. Initializing ReporterNet with ChromBPNet weights improved prediction on smaller reporter libraries, including short tandem repeat (STR) panels, and captured nonlinear effects of AAAC/GTTT repeat copy number on expression. ReporterNet links assay design and library choices to learned sequence features, providing a unified framework for comparing regulatory activity and variant predictions across functional assays.

## Introduction

Cis-regulatory elements control chromatin state and transcription through interactions with transcription factors (TFs) and other regulatory proteins (Pagni et al. 2022). Genome-wide maps of TF binding and histone modifications from ChIP-seq (Barski et al. 2007; Creyghton et al. 2010; Johnson et al. 2007), together with accessibility maps from DNase-seq and ATAC-seq (Boyle et al. 2008; Meuleman et al. 2020; Buenrostro et al. 2013), identify candidate cis-regulatory elements (cCREs) (Moore et al. 2026). Testing whether these candidate elements drive transcription requires functional measurements (Inoue et al. 2017). High-throughput reporter assays provide one such measurement by quantifying how candidate sequences affect reporter expression in a defined cellular and construct context (D’Elia and Fuxman Bass 2025), usually in combination with a minimal promoter (Inoue and Ahituv 2015).

High-throughput reporter assays differ in several key design choices, including where the candidate sequence is placed, whether the construct remains episomal or integrates into chromosomes, and which core promoter drives expression (Inoue et al. 2017; Klein et al. 2020). Here, we use massively parallel reporter assay (MPRA) to refer specifically to an episomal design placing synthesized candidates upstream of a minimal promoter and barcoded reporter gene (Patwardhan et al. 2012), whereas lentivirus-based MPRA (LentiMPRA) integrates an analogous construct into host chromatin (Gordon et al. 2020). Lentiviral integration embeds sequences into chromatin but exhibits integration-site biases and does not reproduce native genomic neighborhoods (Demeulemeester et al. 2015; Degner et al. 2025), whereas episomal plasmids lack canonical chromatin structure and can experience cryptic transcription from the bacterial origin of replication (ORI) or transfection-induced innate immune signaling (Muerdter et al. 2018).

Self-transcribing active regulatory region sequencing (STARR-seq) instead clones candidates into the reporter’s 3′ untranslated region (UTR) downstream of a core promoter (often the plasmid ORI itself in human cells (Muerdter et al. 2018)), so active inserts drive and identify their own transcripts (Arnold et al. 2013; Neumayr et al. 2019). This architecture accommodates longer genomic DNA fragments than conventional oligonucleotide libraries (<300 bp) (Mulvey et al. 2021), but transcribed inserts can modulate mRNA stability, splicing, or polyadenylation in addition to transcription initiation (Lee et al. 2020). STARR-seq protocols also differ in input library complexity: whole-genome STARR-seq (WG-STARR) screens randomly sheared genomic DNA (Neumayr et al. 2019; Liu et al. 2017), whereas ATAC-STARR-seq (ATAC-STARR) enriches for open chromatin by cloning Tn5-tagmented ATAC-seq fragments (Hansen and Hodges 2022).

Because biochemical annotations and reporter designs interrogate distinct steps of gene regulation, ranging from endogenous chromatin accessibility to autonomous transcriptional sufficiency (Benton et al. 2019; Catarino and Stark 2018), they often classify different sequences as active regulatory elements (Inoue et al. 2017; Klein et al. 2020; Zhang et al. 2025a). Controlled experimental comparisons have linked these disagreements to insert position, chromosomal integration, and promoter choice (Klein et al. 2020; Zhang et al. 2025a). However, identifying the specific sequence features responsible for these differences across genome-scale datasets remains difficult because most studies test non-overlapping sequence libraries (Inoue et al. 2017; Klein et al. 2020), and differences in fragment sampling, measurement noise, and processing confound direct sequence-by-sequence comparisons.

Sequence-to-function deep learning provides a principled way to compare assays on a common set of genomic sequences and resolve their differences to individual sequence motifs. Convolutional neural networks (CNNs) and hybrid architectures learn local transcription factor (TF) motifs and higher-order syntax directly from functional genomic readouts (Avsec et al. 2021b; Pampari et al. 2025; Avsec et al. 2021a, 2026; Linder et al. 2025; Cochran et al. 2024; Kelley et al. 2016). However, previous sequence models of reporter activity have largely analyzed individual assay designs in isolation (Movva et al. 2019; de Almeida et al. 2022; Gosai et al. 2024; Agarwal et al. 2025). Training a single model architecture separately on each reporter assay and evaluating all models on the same genomic regions separates each assay’s learned sequence preferences from differences in which sequences happened to be tested experimentally. Base-resolution feature attribution with DeepSHAP/DeepLIFT, followed by de novo motif discovery with TF-MoDISco and cross-model clustering with MotifCompendium, can then systematically map the predictive motif lexicon of each assay (Lundberg and Lee 2017; Shrikumar et al. 2017, 2018; Deshpande et al. 2025).

The Encyclopedia of DNA Elements (ENCODE) consortium maps functional elements in human and mouse genomes (The ENCODE Project Consortium 2012; The ENCODE Project Consortium and Reddy 2026; Luo et al. 2020). Its large reporter datasets, generated to assess regulatory activity and variant effects (Agarwal et al. 2025; Zhang et al. 2025a; Siraj et al. 2026), provide the scale needed to train models for this comparison. Here, we developed ReporterNet to predict reporter activity from DNA sequence and trained it separately on MPRA, LentiMPRA, WG-STARR, and ATAC-STARR datasets in K562 cells (The ENCODE Project Consortium and Reddy 2026; Gosai et al. 2024; Agarwal et al. 2025; Dura et al. 2025; Zhang et al. 2025a; Siraj et al. 2026). ReporterNet performed competitively with published models on the MPRA dataset (Rafi et al. 2025; Gosai et al. 2024; Penzar et al. 2023). Applying a unified architecture across assays enables direct comparison of predictions and motif interpretations while minimizing confounding from model architecture. We compared these models across open chromatin regions, ENCODE cCRE classes (Moore et al. 2026), and fine-mapped genome-wide association study (GWAS) variants (Kanai et al. 2021; Pampari et al. 2025). Comparisons with ChromBPNet models (Pampari et al. 2025) trained on accessibility measurements revealed extensive overlap with the motifs learned by MPRA models. We then used accessibility pretraining to improve ReporterNet on smaller datasets, including libraries that measure the effects of short tandem repeats (STRs) on expression (Zhang et al. 2025b). This framework identifies sequence features shared across assays, highlights those associated with their disagreement, enables systematic comparison of regulatory variant effect predictions, and leverages transfer learning to support activity prediction on limited datasets.

## Results

### ReporterNet predicts sequence-dependent regulatory activity across reporter assay designs

We began by asking how closely different reporter assays agree at the same genomic regions. We analyzed four large K562 datasets (episomal MPRA, LentiMPRA, WG-STARR, and ATAC-STARR) that differ in construct design and input library (**Figure 1a**; **Supplemental Table S1**) (Inoue and Ahituv 2015; Klein et al. 2020). The datasets were generated through ENCODE (The ENCODE Project Consortium and Reddy 2026; Agarwal et al. 2025; Gosai et al. 2024; Siraj et al. 2026; Dura et al. 2025). We identified 2,709 regions with at least 80% reciprocal overlap between MPRA and LentiMPRA test sequences, then quantified STARR-seq activity from library-normalized log₂(RNA/DNA) coverage ratios in the central 40 bp of each matched 200-bp region (**Methods**; **Figure 1b**; **Supplemental Figure S1a**).

**Figure 1.**
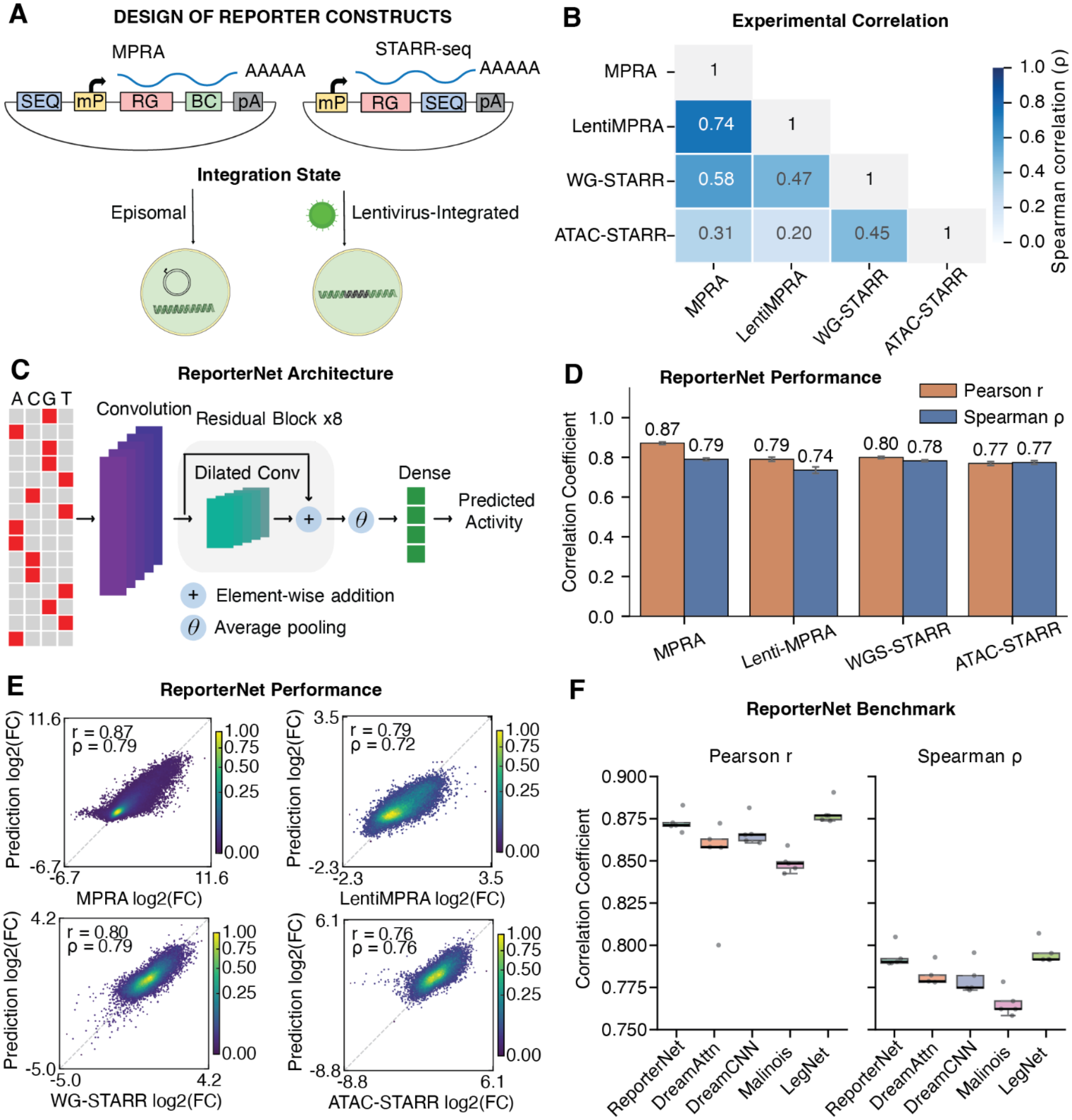
ReporterNet accurately models four reporter assays in K562 cells. **(a)** Construct designs. MPRA places the candidate sequence (SEQ) upstream of a minimal promoter (mP) and reporter gene (RG); STARR-seq places it within the reporter 3′ UTR, where it is included in the transcript (blue). Episomal MPRA uses non-integrating plasmids, whereas LentiMPRA integrates the construct into host chromatin. BC, barcode; pA, polyadenylation sequence. **(b)** Spearman correlations between experimental activity measurements at the 2,709 matched overlapping regions. **(c)** ReporterNet converts one-hot-encoded DNA into an activity prediction through convolutional layers, dilated residual blocks, average pooling, and a dense output layer. **(d)** Prediction accuracy on held-out chromosomes across five cross-validation folds. **(e)** Predicted and measured activity, expressed as log₂(RNA/DNA), for the first cross-validation fold. Each point is a sequence; color indicates normalized local density from low (purple) to high (yellow). Pearson r and Spearman ρ are shown. Three WG-STARR values below −7 and one ATAC-STARR value below −10 were omitted for visualization. **(f)** Accuracy of ReporterNet and published architectures on the K562 MPRA dataset, evaluated with identical chromosome splits across five folds.

Experimental agreement varied substantially across assay pairs. MPRA and LentiMPRA showed the highest concordance (Pearson r = 0.73; Spearman ρ = 0.74), whereas ATAC-STARR correlated least with the other assays, including LentiMPRA (r = 0.20; ρ = 0.20). ATAC-STARR also yielded fewer activity peaks than WG-STARR at a common P < 1 × 10⁻⁵ threshold (65,892 versus 152,401).

The limited overlap between experimental libraries restricts these comparisons and leaves the underlying sequence differences unresolved. A sequence model offers a way to examine both: it can predict activity for a common sequence set and identify the features associated with each assay’s readout.

We therefore developed ReporterNet, a convolutional neural network adapted from BPNet (Avsec et al. 2021b) (**Figure 1c**). ReporterNet predicts one activity value per sequence instead of a base-resolution binding profile. Smaller convolutional kernels and reduced dilation rates accommodate short reporter inserts, while 512 filters per layer, increased from 64 in BPNet, provide greater model capacity. We trained a separate model for each assay using five-fold cross-validation across chromosomes. For MPRA and LentiMPRA, the training target was the measured log₂(RNA/DNA) ratio of each 200-bp tested sequence. In contrast, STARR-seq could not be modeled at the single-fragment level: individual sheared or tagmented fragments with identical start and end coordinates were rarely observed in more than one replicate, producing negative correlations across the union of detected fragments (WG-STARR r = −0.71; ATAC-STARR r = −0.14; **Supplemental Figure S1b**). Aggregating overlapping fragments into region-level coverage resolved this sparsity: summed coverage across peak regions was highly reproducible between replicates (WG-STARR r = 0.89; ATAC-STARR r = 0.97; **Supplemental Figure S1c**). We trained these models on 500-bp genomic windows centered on peaks and GC-matched non-peak regions, using the library-depth-normalized log₂(RNA/DNA) coverage ratio in the central 100 bp as the activity target (**Methods**).

ReporterNet accurately predicted activity on held-out chromosomes in all four assays (mean Pearson r ± SD across five folds: MPRA, 0.8711 ± 0.0054; LentiMPRA, 0.7901 ± 0.0092; WG-STARR, 0.7994 ± 0.0050; ATAC-STARR, 0.7692 ± 0.0087; **Figure 1d,e**). Both STARR-seq models achieved higher correlation within peaks than in GC-matched non-peak regions, indicating that prediction accuracy depends on the genomic regions evaluated (**Supplemental Figure S1d**). We also compared architectures on the K562 MPRA dataset using identical chromosome splits (**Methods**; **Figure 1f**). ReporterNet’s mean Pearson correlation exceeded those of DREAM-Attn (0.8582 ± 0.0256), DREAM-CNN (0.8654 ± 0.0074), and Malinois (0.8485 ± 0.0056), and approached that of LegNet (0.8769 ± 0.0062). Spearman correlations yielded a similar ranking (**Figure 1f**). Together with its consistent accuracy across all four assays, this benchmark shows that ReporterNet can serve as a unified architecture for comparing these datasets while minimizing confounding from architectural differences.

### Model interpretation reveals shared and distinct sequence motifs across reporter assays

At the *GATA1* and *HDAC6* loci, ReporterNet captured fine-scale activity profiles while preserving systematic differences among assays (**Figure 2a**; **Supplemental Figure S2a**). Model predictions tracked experimental measurements closely for a K562 tiling MPRA dataset not used for training (Pearson r = 0.90–0.91) and WG-STARR (r = 0.85–0.89), and moderately for the noisier ATAC-STARR dataset (r = 0.63–0.67). Across both loci, predicted tracks were strongly concordant between episomal MPRA and LentiMPRA (r = 0.72–0.92) but diverged in WG-STARR (r = 0.47–0.62 versus MPRA) and ATAC-STARR (r = 0.12–0.26 versus MPRA).

**Figure 2.**
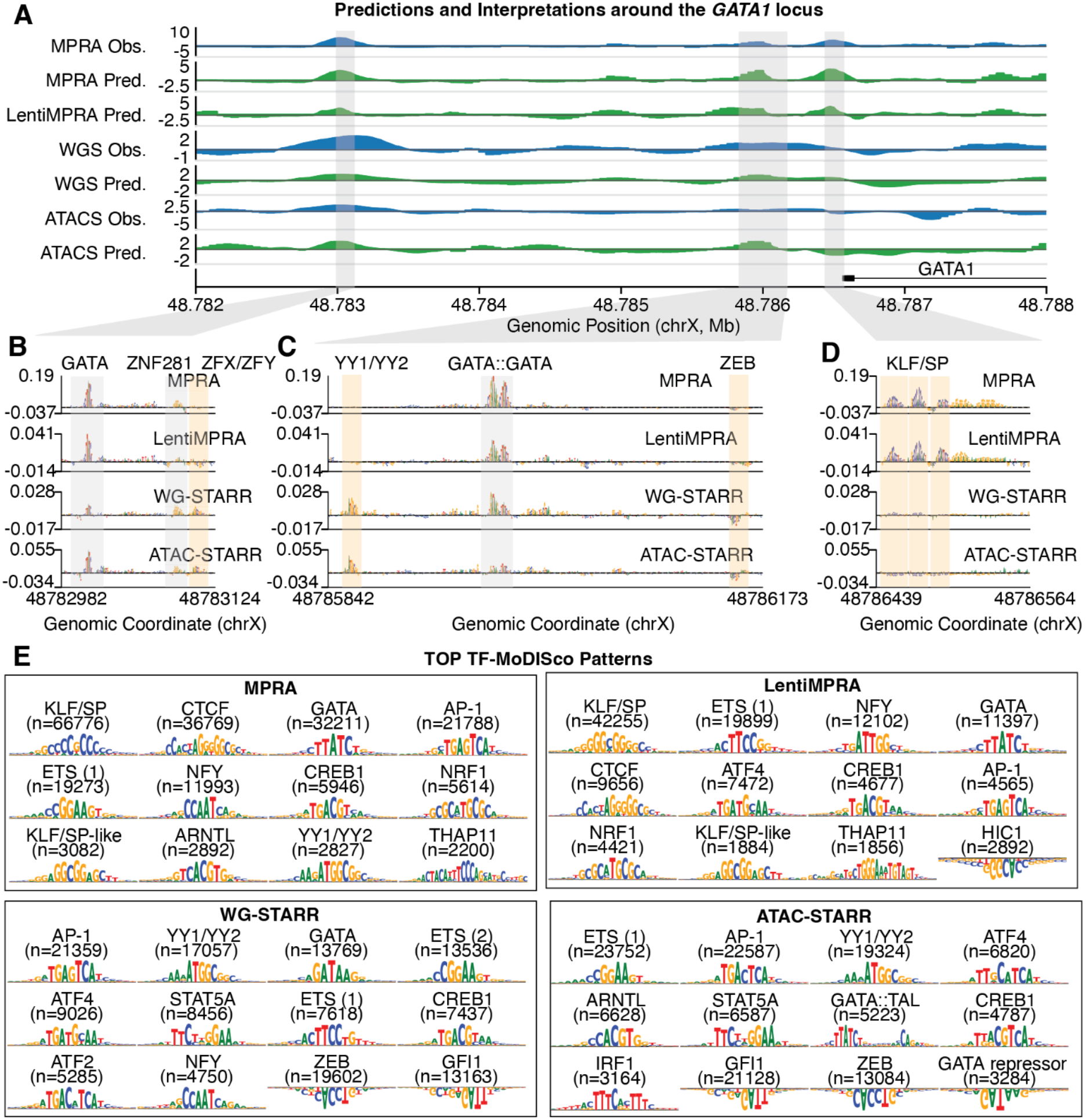
Base-resolution interpretation and motif discovery across accessible regions with ReporterNet models. **(a)** Measured (blue) and predicted (green) activity across the *GATA1* locus. The MPRA measurements come from a separate K562 tiling experiment that was not used for training. Gray bands identify regions shown in b–d. WGS, WG-STARR; ATACS, ATAC-STARR. MPRA and LentiMPRA tracks were robustly normalized; STARR-seq tracks were normalized by RNA and DNA library depths. **(b–d)** DeepSHAP/DeepLIFT contribution scores at base-pair resolution (Shrikumar et al. 2017). Shaded regions mark motifs, including GATA, ZNF281, ZFX/ZFY, YY1/YY2, ZEB, and KLF/SP. Yellow shading highlights motifs contributing differently across assays. **(e)** The top 12 non-repeat motifs discovered by TF-MoDISco (Shrikumar et al. 2018), with logos and counts of supporting sequence segments (seqlets; n). The full motif sets, including repeats, appear in **Supplemental Figure S3**.

Base-resolution DeepSHAP/DeepLIFT attributions (Lundberg and Lee 2017; Shrikumar et al. 2017), computed relative to dinucleotide-shuffled reference sequences, linked these track-level differences to specific motifs (**Figure 2b–d**; **Supplemental Figure S2b and S2c**). Because contribution scores reflect whether a sequence feature predicts assay activity rather than whether a TF physically binds DNA, differences across models highlight motifs whose functional impact depends on the assay. Lineage-defining GATA and bZIP (ATF1) sites contributed positively across all four assays, whereas YY1/YY2 and negatively contributing ZEB motifs were prominent primarily in STARR-seq (**Figure 2c**; **Supplemental Figure S2b**). Conversely, promoter-proximal KLF/SP motifs (Vinson et al. 2011; Rozenberg et al. 2008) at the *GATA1* and *HDAC6* promoters drove strong positive attributions in MPRA and LentiMPRA but little or no signal in either STARR-seq model (**Figure 2d**; **Supplemental Figure S2c**).

To generalize across the accessible genome, we interpreted all four models across 308,340 K562 open chromatin regions (the union of ATAC-seq and DNase-seq peaks) and discovered recurring predictive motifs within the central 500 bp using TF-MoDISco (Shrikumar et al. 2018), annotating patterns against curated TF binding databases (Ovek Baydar et al. 2026; Vorontsov et al. 2024) (**Methods**; **Figure 2e**; **Supplemental Figure S3**). All four reporter models recovered core hematopoietic and ubiquitous activators, including GATA, ETS, and AP-1, whereas MPRA and LentiMPRA selectively enriched promoter-associated KLF/SP and NFY motifs (Vinson et al. 2011; Rozenberg et al. 2008; Oldfield et al. 2019; Benner et al. 2013) and STARR-seq models selectively emphasized YY1/YY2 alongside repressive ZEB and GFI1 patterns.

### MPRA and chromatin accessibility models share more similar predictive motif landscapes than STARR-seq models

We next asked how often the same motifs were identified across models in accessible regions. We assembled a common motif catalog using MotifCompendium to cluster similar patterns across models (Deshpande et al. 2025). Alongside motifs discovered from ReporterNet, the catalog included motifs from K562 ChromBPNet models trained on ATAC-seq or DNase-seq data (Pampari et al. 2025), enabling comparison with sequence features predictive of endogenous accessibility. ChromBPNet predicts total read counts and base-resolution profiles while accounting for enzymatic sequence bias, and we derived contribution scores from its count output. FiNeMo then called instances of these catalog motifs from each model’s contribution scores within the same central 500-bp windows (**Methods**). We refer to the number of resulting calls per motif as motif-instance abundance. Because every model was evaluated over the same genomic windows, this quantity measures differences in predictive motif landscapes across models.

Core erythroid and ubiquitous activator motifs, including ETS, GATA, and bZIP family patterns (AP-1, ATF, CREB1) (Martin and Nguyen 2022), were abundant across all six models (**Figure 3a**). Beyond this shared core, genome-wide motif-instance abundance partitioned the reporter models into two clear groups: episomal MPRA and LentiMPRA clustered tightly together (Spearman ρ = 0.88), as did WG-STARR and ATAC-STARR (ρ = 0.78), whereas cross-group correlations were substantially lower (ρ = 0.55–0.68; **Figure 3b**). Notably, both MPRA models aligned much more closely with endogenous ATAC-seq and DNase-seq ChromBPNet models (ρ = 0.73–0.80) than STARR-seq models did. Thus, predictive motif landscapes grouped the two upstream-insert assays together regardless of whether the construct remained episomal or integrated into chromatin (Klein et al. 2020; Buitrago et al. 2026). Because these four datasets also differ in core promoter, input library composition, and region-level STARR-seq signal aggregation, this grouping reflects the combined effect of construct and dataset design rather than insert position alone.

**Figure 3.**
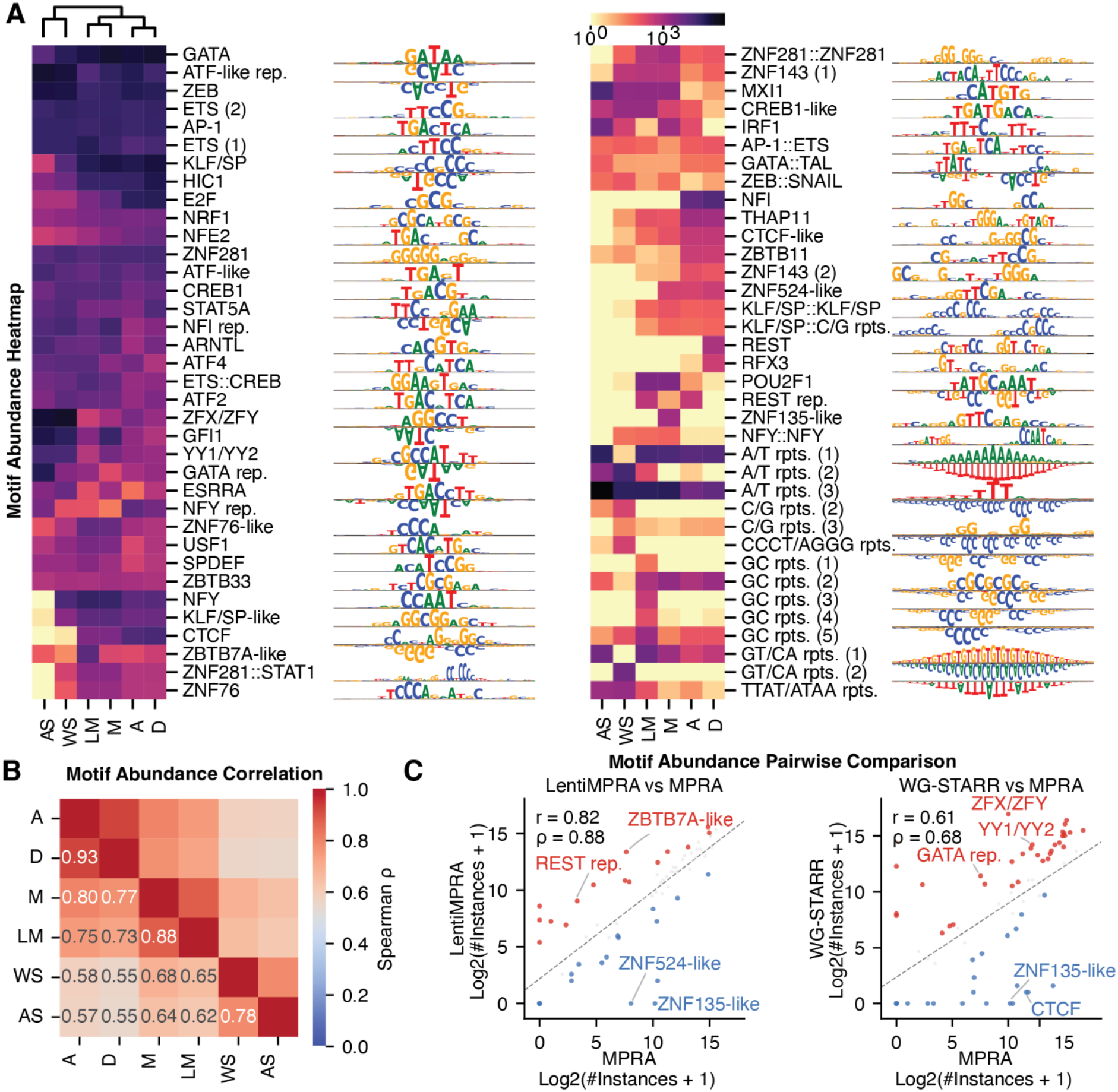
Comparison of predictive motif landscapes across reporter and accessibility models. **(a)** Numbers of FiNeMo motif calls within the same accessible regions for ATAC-STARR (AS), WG-STARR (WS), LentiMPRA (LM), MPRA (M), ATAC-seq (A), and DNase-seq (D) models. Heatmaps show log-scaled counts with hierarchical clustering. Motif logos and annotations are shown alongside the heatmaps. rep., repressor-associated pattern; rpts., repeats. **(b)** Spearman correlations (ρ) between motif-instance counts across models. **(c)** Comparisons of log₂(count + 1) for LentiMPRA versus MPRA and WG-STARR versus MPRA. Dashed lines are regression fits; Pearson r and Spearman ρ are shown. Red and blue identify motifs with relatively more calls in the y-axis and x-axis assay, respectively; gray indicates smaller deviations. The largest non-repeat deviations are labeled. rep., repressor-associated pattern. All pairwise comparisons appear in **Supplemental Figure S4**.

Specific motif families drove this separation (**Figure 3a,c**). MPRA and accessibility models recovered far more promoter-associated KLF/SP instances and architectural CTCF instances (Ong and Corces 2014; Kubo et al. 2021) than STARR-seq models. Conversely, STARR-seq models recovered substantially more negatively contributing repressor motifs (GFI1 and ZEB, matching patterns enriched in STARR-seq-derived silencer catalogs (Moore et al. 2026)), more GATA instances with negative (repressive) contributions alongside activating GATA sites (Yu et al. 2009), and more instances of YY1/YY2 and ZFX/ZFY, two factor families that bind preferentially downstream of transcription start sites (TSSs) (Ni et al. 2020; Duttke et al. 2024). Accessibility models uniquely recovered NFI motifs, consistent with NFI’s role in maintaining chromatin openness rather than autonomously driving minimal-promoter transcription (Sahu et al. 2022; Adam et al. 2020).

Finer differences distinguished assays within each pair. LentiMPRA recovered more negatively contributing REST instances than episomal MPRA, consistent with chromatin-dependent REST corepressor recruitment on integrated templates (Zheng et al. 2009), alongside shifts at ZNF135- and ZNF524-like motifs and negative GC-rich repeats (**Figure 3c**). Within the STARR-seq pair, ATAC-STARR recovered fewer NFY-, ZNF76-, and ZNF143-like instances than WG-STARR (**Figure 3a**; **Supplemental Figure S4**), while both STARR-seq models enriched negatively contributing AT-rich repeats that may destabilize transcribed 3′-UTR reporter mRNAs via AU-rich element decay (Lee et al. 2020; Siegel et al. 2022; Jing et al. 2005).

### Motif effects differ in magnitude as well as abundance across assays

Motif-instance abundance reflects how frequently a motif is used across accessible regions, not how strongly an individual site alters predicted activity. We therefore quantified per-motif effect magnitude using two complementary metrics (**Figure 4a**). First, we inserted each motif’s consensus sequence into 100 dinucleotide-shuffled backgrounds and averaged the change in prediction, yielding a marginalized insertion effect. Second, we summed the base contributions at each called genomic instance and averaged across instances, yielding a native-sequence contribution score (**Methods**). Insertion effects test a sequence perturbation; native-sequence scores summarize attributions in the original sequence contexts. Across motifs, the two measures were positively correlated in all assays (Spearman ρ = 0.59–0.88; **Figure 4b,c**; **Supplemental Figure S5a**). In MPRA, CTCF had a larger insertion effect than native-sequence score, whereas NFY::NFY and ZNF143 had larger native-sequence scores. Across assays, most motifs had smaller native-sequence scores than marginalized insertion effects and fell below the identity line (**Figure 4b; Supplemental Figure S5a**). This offset likely arises because genomic instances include weaker non-consensus motif matches and buffered flanking sequences, whereas insertion tests place an optimal consensus motif into neutral shuffled DNA (Waters et al. 2021). Neither measure tracked motif abundance closely (marginalized effects, ρ = −0.18 to 0.04; native-sequence scores, ρ = −0.10 to 0.08; **Figure 4d,e**; **Supplemental Figure S6**). Notably, relatively uncommon composite motifs such as NFY::NFY and GATA::TAL exerted strong effects (**Figure 4d**; **Supplemental Figure S6**).

**Figure 4.**
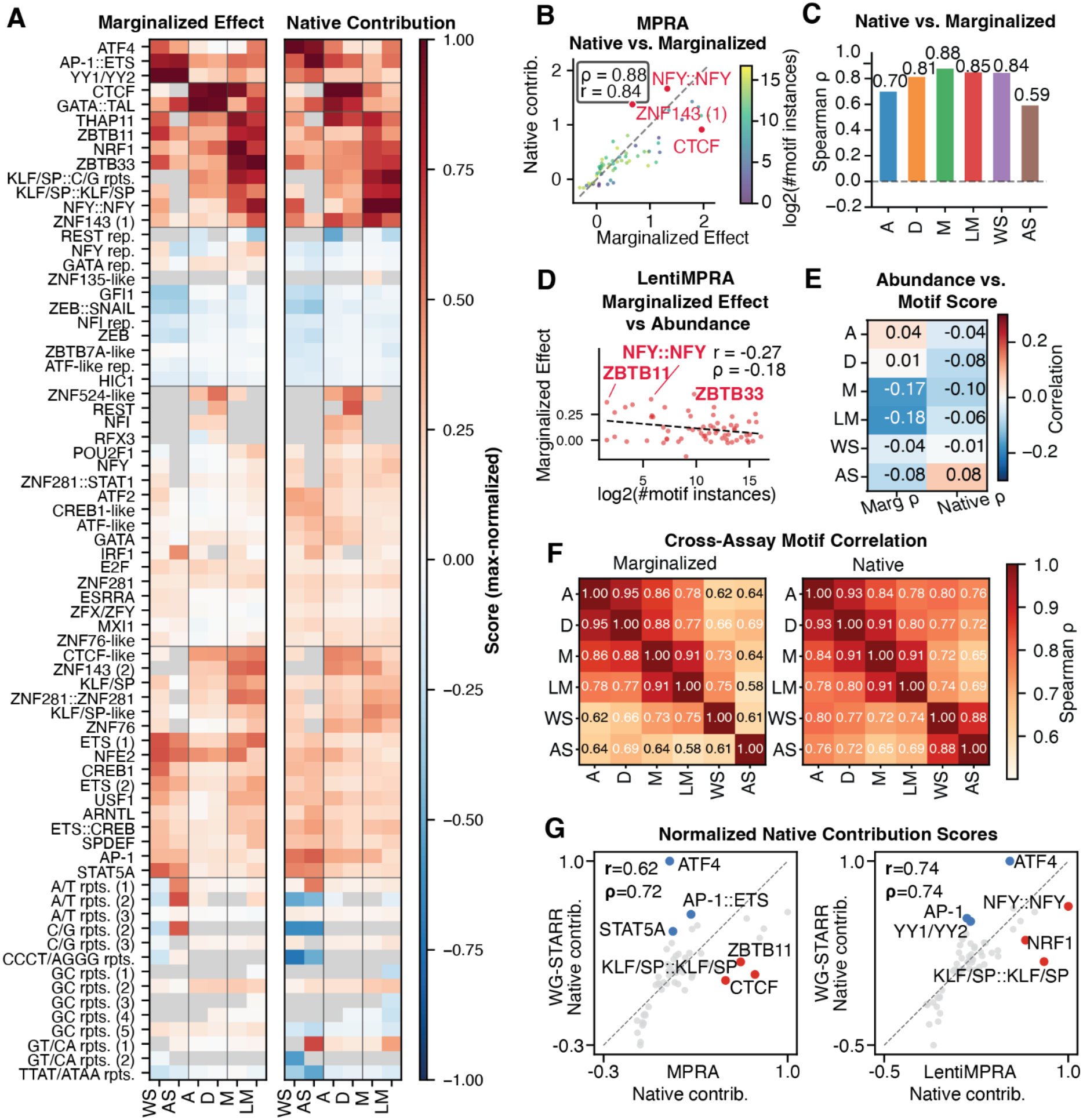
Motif insertion effects and contributions in genomic sequences. **(a)** Marginalized insertion effects and native-sequence contribution scores for WG-STARR (WS), ATAC-STARR (AS), ATAC-seq (A), DNase-seq (D), MPRA (M), and LentiMPRA (LM). Insertion effects measure mean prediction changes after adding a motif consensus to shuffled backgrounds. Native-sequence scores average summed base contributions over called genomic motif instances. Within each assay, each metric is divided by its maximum absolute value across motifs. Gray marks motifs without FiNeMo calls. rep., repressor-associated pattern; rpts., repeats. **(b)** Comparison of the two summaries in MPRA. Colors show log-transformed motif-instance counts; the dashed line is y = x. The three largest non-repeat deviations are labeled. Other assays appear in **Supplemental Figure S5**. **(c)** Spearman correlations (ρ) between insertion effects and native-sequence scores within each model. **(d)** Insertion effects versus log-transformed motif-instance counts for LentiMPRA. Labels identify the three non-repeat motifs with the greatest positive insertion effects. Other assays appear in **Supplemental Figure S6**. **(e)** Spearman correlations between motif-instance abundance and each motif summary. **(f)** Spearman correlations between assays for insertion effects (left) and native-sequence scores (right). **(g)** Native-sequence scores for WG-STARR versus MPRA (left) and LentiMPRA (right), scaled within each assay. Dashed lines denote y = x; the largest non-repeat differences are labeled. **Supplemental Figures S7 and S8** provide the remaining comparisons for native-sequence scores and insertion effects, respectively.

To compare assays with different prediction scales, we normalized each metric within each assay by the maximum absolute value across motifs. Clustering these normalized values again separated STARR-seq from MPRA and accessibility models (**Supplemental Figure S5b**). Native-sequence scores agreed particularly well between MPRA and accessibility models (ATAC-seq, ρ = 0.84; DNase-seq, ρ = 0.91; **Figure 4f**), showing that their similarity extends from the number of recovered instances to the relative contributions assigned to motifs.

Normalized effect sizes across all six models again separated the STARR-seq models from the MPRA and accessibility models. They also showed that several rare motifs have much stronger per-site effects than abundant core motifs (**Figure 4a,g; Supplemental Figures S5b, S7, S8**). Chromatin-architectural and pioneer complexes, most notably CTCF and the erythroid composite motif GATA::TAL (Owens et al. 2019; Yang et al. 2025; Hu et al. 2011), exerted their largest normalized effects in ChromBPNet accessibility models. Upstream-insert MPRA models assigned the strongest positive weights to promoter-proximal motifs, including tandem KLF/SP::KLF/SP sites and TSS-upstream binders THAP11 and ZNF143 (Dejosez et al. 2010; Ngondo-Mbongo et al. 2013), with episomal MPRA weighting CTCF and THAP11 more strongly than LentiMPRA, and LentiMPRA weighting NRF1, NFY::NFY (Vinson et al. 2011), ATF4, and AP-1::ETS more strongly (**Figure 4g**; **Supplemental Figure S7**).

In contrast, STARR-seq models assigned their largest positive normalized effects to ATF4, AP-1::ETS, YY1/YY2, and (in WG-STARR relative to MPRA) STAT5A (Gillinder et al. 2017; Rani et al. 2014), alongside pronounced negative effects for repressors ZEB, ZEB::SNAIL, and GFI1 (**Figure 4a,g**). Together, **Figures 3 and 4** show that assay design shapes both which motifs are detected across open chromatin and how strongly individual motif occurrences shift predicted output.

### Sequence-based predictions improve cross-assay agreement and distinguish different classes of regulatory elements

Experimental reporter measurements combine true sequence-driven regulatory activity with technical noise from barcoding, lentiviral integration sites, and fragment sampling. We therefore asked whether ReporterNet predictions, which capture only the sequence-dependent signal, agreed more closely across the 2,709 shared genomic regions than the raw measurements did. Model predictions improved cross-assay Spearman correlations over experimental measurements for five of the six assay pairs (**Figure 5a,b; Supplemental Figure S9**), increasing concordance from ρ = 0.74 to 0.84 for MPRA versus LentiMPRA, from ρ = 0.58 to 0.64 for MPRA versus WG-STARR, and from ρ = 0.47 to 0.56 for LentiMPRA versus WG-STARR. Averaging forward and reverse-complement predictions yielded no further gain, consistent with reverse-complement augmentation during training, whereas marginalizing the extra 300 bp of STARR-seq flanking sequence over 20 dinucleotide-shuffled backgrounds further increased WG-STARR agreement with MPRA (from ρ = 0.64 to 0.68) and with LentiMPRA (from ρ = 0.56 to 0.59), and slightly increased MPRA-versus-ATAC-STARR concordance (from ρ = 0.29 to 0.31). Filtering out experimental noise with sequence models thus reveals strong agreement between episomal and integrated upstream MPRAs, while the remaining differences from STARR-seq are consistent with distinct learned sequence preferences.

**Figure 5.**
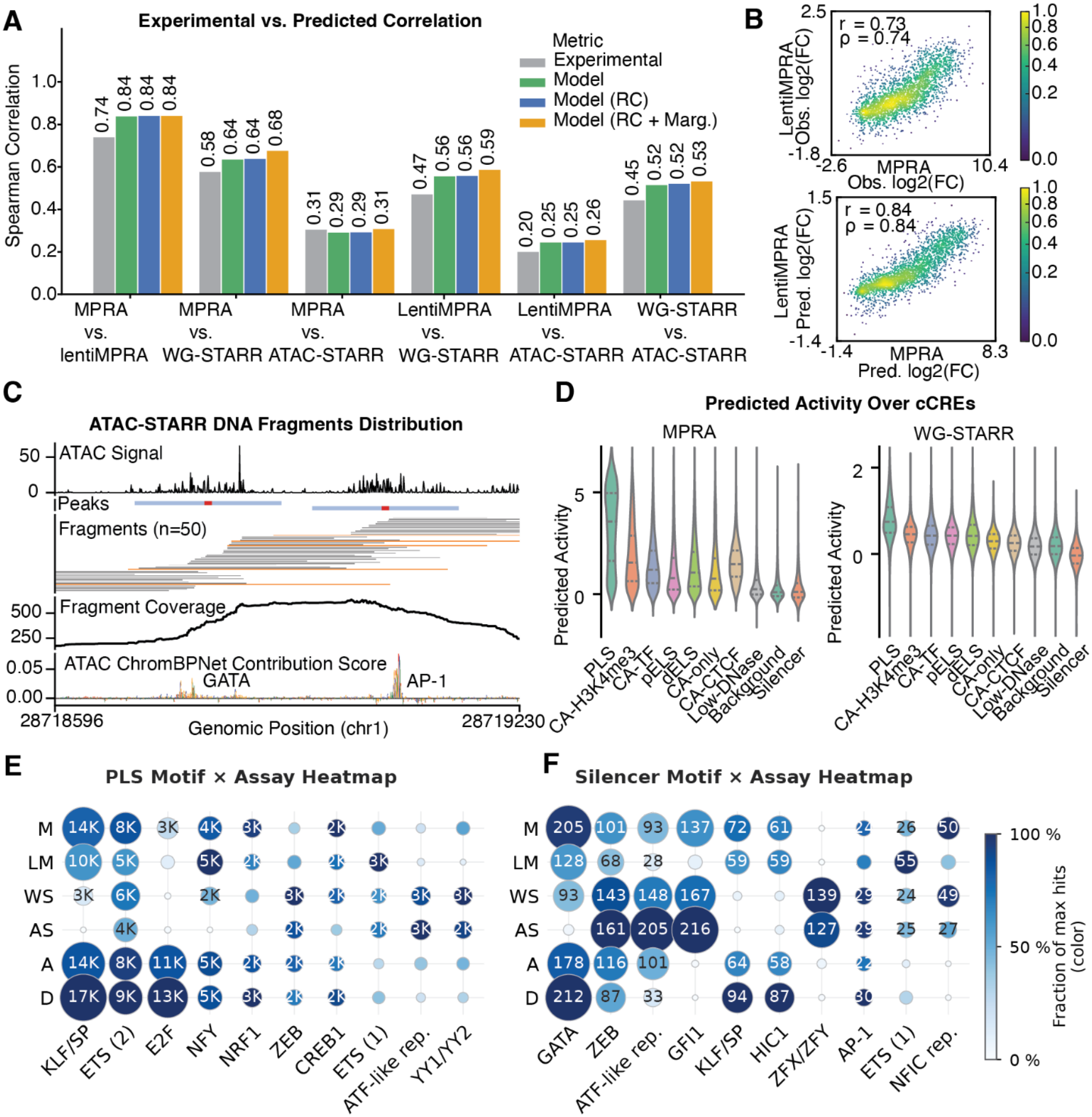
Cross-assay agreement and predicted activity across regulatory element classes. **(a)** Pairwise Spearman correlations between assays for experimental measurements, model predictions, predictions averaged over forward and reverse-complement orientations (Model RC), and predictions additionally averaged over shuffled backgrounds (Model RC + Marg.). Values are shown above the bars. **(b)** Observed (top) and predicted (bottom) log₂(RNA/DNA) values for MPRA and LentiMPRA across matched genomic regions. Color indicates local point density; Pearson (r) and Spearman (ρ) correlations are annotated. Other assay pairs appear in **Supplemental Figure S9**. **(c)** ATAC-STARR DNA fragments at chr1:28,718,596–28,719,230. Tracks show ATAC-seq signal, summit-centered 200-bp windows (red bands mark summits), 50 sampled DNA fragments, total fragment coverage, and ATAC ChromBPNet contribution scores. Orange fragments span the entire 200-bp window. **(d)** Predictions for ENCODE cCRE classes, annotated silencers, and dinucleotide-shuffled backgrounds from MPRA (left) and WG-STARR (right) models (Moore et al. 2026). Dashed lines indicate quartiles. PLS, promoter-like; pELS, proximal enhancer-like; dELS, distal enhancer-like; CA-H3K4me3, accessible with H3K4me3; CA-TF, accessible with TF binding; CA-CTCF, accessible with CTCF binding; CA-only, accessible only; Low-DNase, low DNase signal. Predictions from all models appear in **Supplemental Figure S10**. **(e–f)** The 10 most abundant predictive motifs in promoter-like elements **(e)** and annotated silencers **(f)**. Dot size indicates motif-instance count; color shows the count relative to the maximum for that motif across models. Other cCRE classes appear in **Supplemental Figure S11**.

To understand why ATAC-STARR showed weaker activity signals and lower cross-assay agreement, we examined the DNA fragments cloned into its input library. Unlike WG-STARR, which uses randomly sheared genomic DNA, ATAC-STARR clones fragments generated by Tn5 transposase, which cuts preferentially inside the most accessible center of open chromatin (Buenrostro et al. 2015). As a result, ATAC-STARR fragments frequently started or ended right at ATAC-seq peak summits rather than spanning across them (**Figure 5c; Supplemental Figure S10a**). In a representative DNA replicate (ENCFF196TXI), only 8% of fragments overlapping a 200-bp summit-centered window covered the entire window. Because key TF binding sites such as GATA and AP-1 are concentrated near peak summits, cutting at the summit often splits individual motifs or separates collaborating sites across different fragments (**Figure 5c**). Combined with lower library complexity (65,892 active peaks at P < 10⁻⁵ versus 152,401 in WG-STARR), this fragmentation of regulatory elements helps explain the weaker signal and motif recovery in this K562 ATAC-STARR dataset.

We then extended the comparison to ENCODE-annotated K562 cCREs and annotated silencers, using dinucleotide-shuffled sequences as backgrounds (Moore et al. 2026). MPRA and LentiMPRA models assigned higher activity to active cCRE classes than to background, with the largest differences at promoter-like elements (one-sided Mann–Whitney U tests with Benjamini–Hochberg correction; effect size r: MPRA, r = 0.87; LentiMPRA, r = 0.63; both p_adj_ < 2.2 × 10⁻¹⁶; **Figure 5d**; **Supplemental Figure S10b**). This agrees with previous evidence that upstream-insert assays favor promoter-associated activity (Klein et al. 2020; Zhang et al. 2025a). Both models showed bimodal predictions at promoter-like elements, including a subset with particularly high activity. MPRA also scored CA-CTCF and CA-H3K4me3 elements highly relative to background (r = 0.78 and 0.72, respectively), consistent with its strong CTCF motif effects (**Figure 4a**).

WG-STARR assigned higher activity to most active cCRE classes than to background, except Low-DNase regions. ATAC-STARR showed elevated predictions only for distal enhancer-like and CA-TF elements. The clearest difference from MPRA emerged at annotated silencers: neither MPRA model assigned them significantly lower activity than background (MPRA, p_adj_ = 0.10; LentiMPRA, p_adj_ = 1.0), whereas both STARR-seq models did (WG-STARR, r = −0.43; ATAC-STARR, r = −0.33; both p_adj_ < 2.2 × 10⁻¹⁶) (Moore et al. 2026; Hansen and Hodges 2022). ChromBPNet models predicted higher accessibility across active cCRE classes except Low-DNase regions and modestly lower accessibility at silencers (ATAC, r = −0.17; DNase, r = −0.08; both p_adj_ < 1 × 10⁻¹⁷). These comparisons reflect differences from background within each model’s output scale. Because these ENCODE silencer annotations were defined using negative activity scores from the same K562 WG-STARR dataset (ENCSR661FOW) (Moore et al. 2026), lower STARR-seq model predictions reflect recovery of those annotations rather than independent validation of greater silencer sensitivity. Across individual cCRE classes, pairwise prediction correlations were strongest between ATAC-seq and DNase-seq models and between MPRA and LentiMPRA models, whereas ATAC-STARR showed the weakest agreement with non-STARR-seq models, including slightly negative correlations at CA-H3K4me3 and CA-CTCF elements (**Supplemental Figure S10c**).

Predictive motif distributions across cCRE classes mirrored these element-level scores (**Figure 5e,f**; **Supplemental Figure S11**). Within promoter-like elements, and especially within the high-activity upper mode of bimodal MPRA and LentiMPRA predictions, MPRA models recovered dense KLF/SP, NFY, NRF1, E2F, and ETS instances (Dynan and Tjian 1983; Kaczynski et al. 2003; Dolfini et al. 2012; Virbasius and Scarpulla 1994; Hollenhorst et al. 2007), whereas STARR-seq models recovered ETS sites but far fewer canonical proximal-promoter motifs. Conversely, at annotated silencers, STARR-seq models recovered markedly more negatively contributing ZEB- and GFI1-like instances than MPRA models, demonstrating that each assay’s cCRE class preferences follow directly from its learned motif weights.

### Chromatin accessibility models outperform reporter models in prioritizing fine-mapped GWAS variants

High-throughput reporter assays are widely used to functionally dissect noncoding variants nominated by GWAS and quantitative trait locus (QTL) studies, including erythroid trait loci in K562 cells (Ulirsch et al. 2016; Mulvey et al. 2021; Roman and Mohlke 2018; Fu et al. 2023). We therefore asked how assay-specific sequence preferences affect causal variant prioritization across statistically fine-mapped red blood cell trait variants from biobank-scale GWAS (Pampari et al. 2025; Kanai et al. 2021). For each model, we selected variants within the top 0.5% to 20% of absolute predicted allelic effect sizes and quantified fold enrichment for high-confidence fine-mapped variants across increasing maximum posterior inclusion probability (maxPIP) thresholds (**Methods**).

Enrichment of high-PIP variants generally increased with both effect-size stringency and maxPIP threshold, most strongly for the ChromBPNet accessibility models (ATAC-seq, DNase-seq) and episomal MPRA (Figure 6a,b; Supplemental Figure S12). LentiMPRA showed little gain until the most stringent cutoff (top 0.5%), and the STARR-seq models showed the weakest enrichment (**Figure 6a,b**; **Supplemental Figure S12**). Summarized by area under the enrichment curve, the endogenous accessibility models outperformed all four reporter models at the strictest cutoffs, followed by episomal MPRA, LentiMPRA, ATAC-STARR and WG-STARR (**Figure 6b**). Both biological and methodological differences likely contribute to this ranking. Biologically, ChromBPNet scores variants within 2,114 bp of native genomic sequence (versus 200 bp or 500 bp for ReporterNet) and captures effects on endogenous chromatin opening mediated by pioneer and architectural factors. Methodologically, the episomal MPRA model was trained on a large library specifically designed around complex-trait GWAS loci (Gosai et al. 2024; Siraj et al. 2026), whereas the STARR-seq models were trained on 100-bp region-aggregated coverage ratios that may smooth out single-nucleotide effects. Consistent with assay-specific prioritization, top-0.5% variant sets overlapped substantially within the accessibility (46.6% Jaccard), STARR-seq (31.2%), and MPRA (25.1%) pairs, but far less across assay classes (7.8%–20.7%; **Figure 6c**; cross-model effect correlations ρ = 0.79–0.93 within pairs versus 0.53–0.78 across groups, **Supplemental Figure S13**).

**Figure 6.**
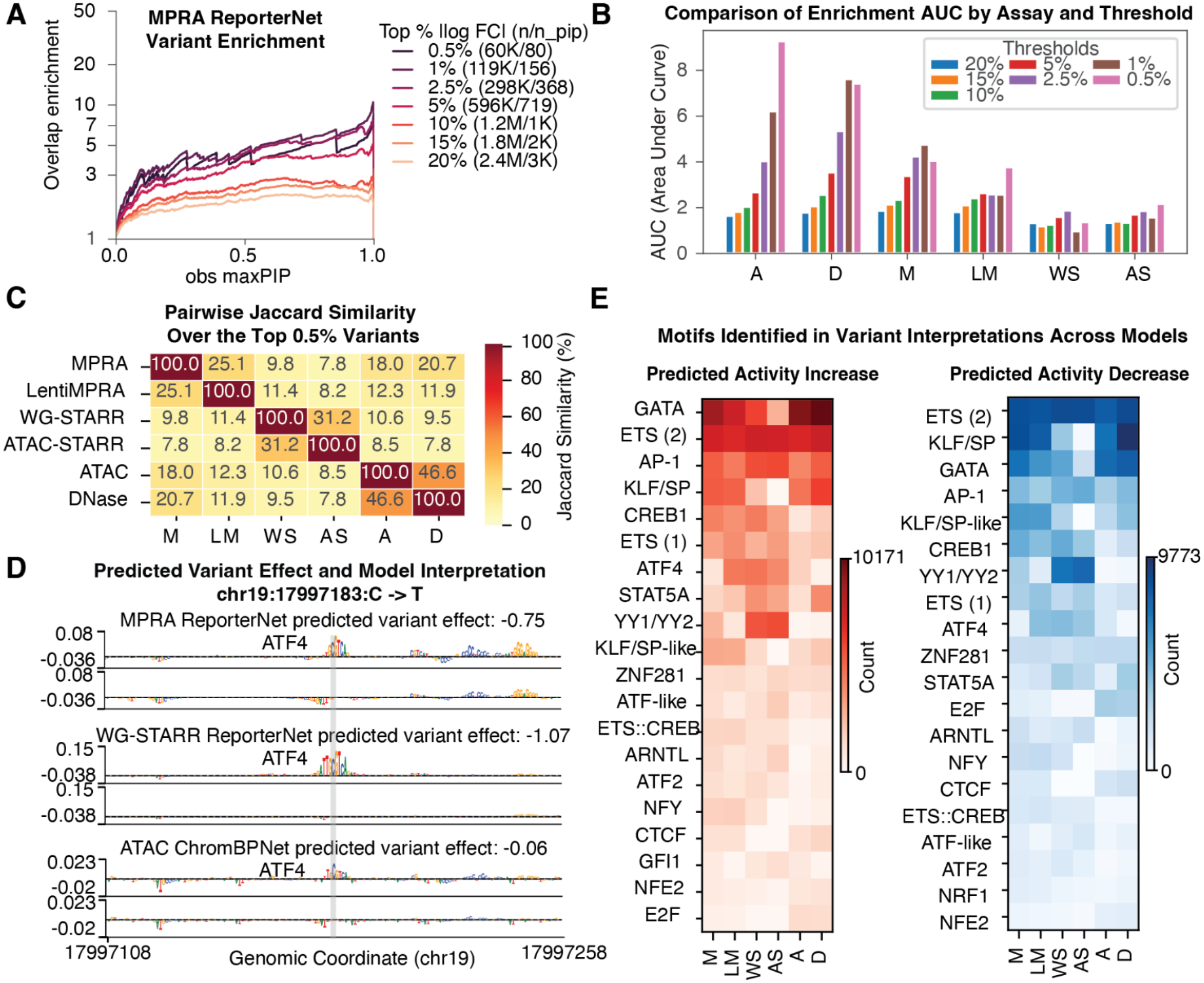
Fine-mapped GWAS variant prioritization and interpretation of predicted allelic effects. **(a)** Enrichment of fine-mapped variants among variants with large predicted effects. Curves show observed overlap divided by expected overlap (log-scaled y-axis) across thresholds on maximum posterior inclusion probability (maxPIP). Each curve selects variants above an absolute-effect cutoff, from the top 0.5% to the top 20%. Legends report the selected fraction, total variant count (n), and count with a valid PIP (n_pip). **(b)** Area under the enrichment curve across PIP thresholds for each model and effect-size cutoff. A, ATAC; D, DNase; M, MPRA; LM, LentiMPRA; WS, WG-STARR; AS, ATAC-STARR. **(c)** Pairwise Jaccard similarity (%) between sets of variants in the top 0.5% of absolute predicted effects. Colors range from low (yellow) to complete (dark red) overlap. Abbreviations match panel b. **(d)** Predictions and contribution scores for chr19:17997183:C→T from MPRA, WG-STARR, and ATAC models. Predicted effects are annotated; the gray box marks the variant, which disrupts an ATF-family motif. All six models and additional examples appear in **Supplemental Figure S14**. **(e)** The most frequent motifs overlapping variants predicted to increase (red, left) or decrease (blue, right) activity in each model.

Individual variants connected these differences to specific sequence features. At chr19:17997183, the C→T substitution disrupted an ATF-family motif with stronger contributions in reporter models than in accessibility models, producing larger predicted reporter effects (**Figure 6d**; **Supplemental Figure S14a**). Conversely, at chr6:166247503, accessibility models predicted a larger effect for a variant disrupting an ATF4 motif adjacent to a ZNF460-like motif (**Supplemental Figure S15a**). Although these two loci differ in broader sequence context and do not by themselves establish cofactor cooperation, they motivate targeted perturbation tests of context-dependent ATF4 activity. Other examples included a variant creating a STAT5A-like motif with larger predicted effects in STARR-seq models and a variant creating a CTCF motif with larger effects in MPRA models (**Supplemental Figures S14b and S15b**).

To summarize the motifs associated with large predicted effects, we took the union of variants in the top 0.5% of absolute effects across all six models. We interpreted both alleles, then called motifs overlapping the variant in the allele with higher predicted activity (**Methods**). ETS, GATA, KLF/SP, and AP-1 motifs were common among both activity-increasing and activity-decreasing variants (**Figure 6e**). The differences between models mirrored their motif preferences across accessible regions: ATAC-STARR recovered fewer GATA motifs, STARR-seq recovered more YY1/YY2 and STAT5A motifs, and MPRA recovered more NFY and KLF/SP motifs. These motif counts link variant prioritization to the sequence features emphasized by each model.

### Pretraining on chromatin accessibility improves MPRA prediction in data-limited short-tandem-repeat libraries

The motifs shared by MPRA and accessibility models suggested that accessibility pretraining could reduce the amount of reporter data needed for training (**Figures 3 and 4**). This would be useful for the many MPRA studies with limited library sizes (Nikolados et al. 2022; Jin et al. 2024). We initialized ReporterNet with K562 ATAC-seq ChromBPNet weights and fine-tuned it on subsampled K562 MPRA datasets. Weight transfer required a 21-bp first-layer kernel rather than the standard 7-bp kernel, so we also trained a 21-bp-kernel model from scratch.

Pretraining provided the largest gains in test-set Spearman correlation at the smallest training-set sizes (**Figure 7a**). Its advantage over the 21-bp scratch model diminished as more training data became available, and standard ReporterNet performed best with larger training sets.

**Figure 7.**
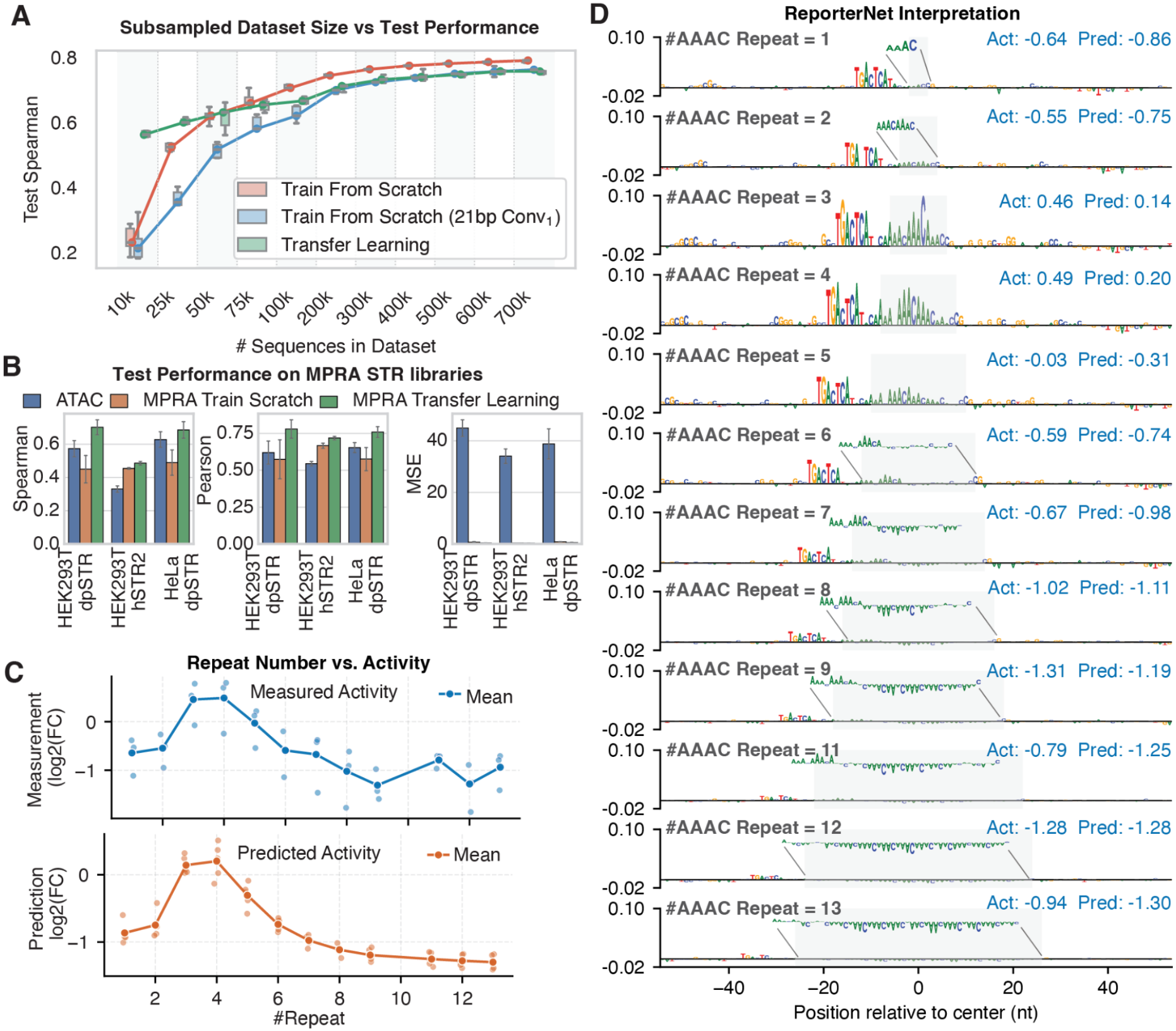
Transfer learning from ChromBPNet improves prediction with limited MPRA data. **(a)** Test-set Spearman correlation across dataset sizes for standard ReporterNet trained from scratch, ReporterNet with a 21-bp first-layer kernel trained from scratch, and ReporterNet initialized from ChromBPNet. **(b)** Performance on hSTR2 and dpSTR (deep perturbation of STRs) libraries in HEK293T cells and the dpSTR library in HeLa-S3 cells. Comparisons include ReporterNet trained from scratch, ReporterNet initialized from ChromBPNet and fine-tuned on STR reporter measurements, and ChromBPNet applied without STR MPRA fine-tuning. Mean squared error (MSE), Spearman correlation, and Pearson correlation are shown. **(c)** Measured (top) and predicted (bottom) reporter activity across AAAC/GTTT repeat numbers for a sequence from chr3:31981271–31981379 (hg38). Dots show experimental replicates or predictions from individual folds; lines show their means. **(d)** Base-resolution contribution scores across repeat numbers from ReporterNet initialized from ChromBPNet and fine-tuned on the STR library, for the sequence in panel c.

We next evaluated transfer learning on three smaller MPRA libraries (∼37,000–64,000 sequences) assaying promoter-proximal short tandem repeat (STR) variation (Zhang et al. 2025b), a class of polymorphic elements implicated in tuning human gene expression and TF binding (Horton et al. 2023; Fotsing et al. 2019). These libraries comprised hSTR2 (64,424 sequences) and dpSTR (49,956) in HEK293T cells and dpSTR in HeLa-S3 cells (37,390). Initializing ReporterNet with ChromBPNet weights pretrained on matched HeLa-S3 or closely related HEK293 ATAC-seq data (**Methods**) consistently outperformed training from scratch across all three libraries (**Figure 7b**).

ChromBPNet also captured aspects of STR reporter activity without any reporter fine-tuning. On both dpSTR libraries, its accessibility predictions had higher Pearson and Spearman correlations with measured reporter expression than ReporterNet trained from scratch. Mean squared error (MSE) was higher without fine-tuning, as expected given the different units and uncalibrated scales of ChromBPNet bias-corrected log-count predictions and reporter log₂(RNA/DNA) ratios. Together, these results support shared sequence determinants of accessibility and STR reporter activity.

We used the AAAC/GTTT repeat series at chr3:31981271–31981379 to examine whether the models could capture and interpret a nonlinear expression pattern measured in the source study (Zhang et al. 2025b). Surprisingly, ChromBPNet accessibility predictions correlated with reporter expression without STR MPRA fine-tuning (Spearman ρ = 0.87; **Supplemental Figure S17**). ReporterNet initialized from ChromBPNet and fine-tuned on the STR library reached ρ = 0.90 (**Supplemental Figure S16**). Its contribution scores were positive across shorter repeat tracts and negative across longer tracts, paralleling the rise and fall in measured expression (**Figure 7c,d**).

Notably, ChromBPNet without any reporter fine-tuning predicted the same nonlinear rise-and-fall relationship between AAAC/GTTT repeat copy number and chromatin accessibility (**Supplemental Figure S17**). This parallel suggests that the nonlinear expression curve may be driven by changes in local chromatin accessibility, potentially through repeat-length-dependent nucleosome positioning (Segal and Widom 2009; Lorch et al. 2014) or a shift from cooperative TF binding at moderate repeat lengths to steric hindrance at longer tracts (Horton et al. 2023). More broadly, these results demonstrate that pretraining on endogenous accessibility transfers generalizable chromatin sequence grammar to data-limited reporter experiments, even across closely related cellular contexts (HEK293 to HEK293T).

## Discussion

Functional reporter readouts reflect an interplay between intrinsic DNA sequence grammar and the experimental context in which a sequence is assayed (Inoue et al. 2017; Klein et al. 2020; Zhang et al. 2025a). By training a single neural network architecture separately on episomal MPRA, LentiMPRA, WG-STARR, and ATAC-STARR datasets in K562 cells, building on prior single-assay models (Movva et al. 2019; de Almeida et al. 2022; Gosai et al. 2024; Agarwal et al. 2025), ReporterNet separates sequence-driven regulatory signal from experimental noise and allows direct comparison across identical genomic sequences. Across matched regions, model predictions agreed substantially better than raw measurements (reaching ρ = 0.84 between episomal MPRA and LentiMPRA), suggesting that a substantial proportion of the apparent discordance between upstream MPRAs likely stems from technical noise, whereas the remaining divergence between upstream MPRAs, 3′-UTR STARR-seq, and endogenous chromatin accessibility reflects systematic differences in the motif syntax of TFs that mediate assay-specific effects.

The primary axis of motif divergence separated upstream-insert MPRAs from 3′-UTR STARR-seq, aligning with controlled construct comparisons implicating insert position and core-promoter architecture (Klein et al. 2020; Zhang et al. 2025a). Upstream MPRA models strongly weighted canonical proximal-promoter motifs (KLF/SP, NFY, NRF1, THAP11, and ZNF143 (Dejosez et al. 2010; Ngondo-Mbongo et al. 2013; Dynan and Tjian 1983; Kaczynski et al. 2003; Dolfini et al. 2012; Virbasius and Scarpulla 1994)) and scored promoter-like cCREs highest, consistent with upstream inserts either cooperating at short range with the minimal promoter or initiating transcription autonomously, an effect amplified when minimal promoters have low basal activity (van Arensbergen et al. 2019; Nguyen et al. 2016; Tan et al. 2026). Conversely, placing promoter-like sequences inside the 3′ UTR in STARR-seq can trigger competing internal transcription initiation or aberrant RNA processing that depletes full-length reporter mRNAs (Hansen and Hodges 2022; Niu et al. 2020), explaining their muted KLF/SP and NFY attributions. In the opposite direction, STARR-seq models selectively emphasized TSS-downstream binders (YY1/YY2 and ZFX/ZFY (Ni et al. 2020; Duttke et al. 2024; Xi et al. 2007)), intronic/distal STAT5A sites (Gillinder et al. 2017; Rani et al. 2014), and repressive ZEB, ZEB::SNAIL, and GFI1 motifs (Moore et al. 2026; Hansen and Hodges 2022). In addition, higher basal transcription from the plasmid ORI promoter (Muerdter et al. 2018) and the presence of nearby activating motifs within longer 250–500-bp fragments may give STARR-seq a wider baseline range for detecting repression, although 3′-UTR RNA destabilization (such as AU-rich element decay (Lee et al. 2020; Siegel et al. 2022; Jing et al. 2005)) can produce indistinguishable negative readouts. Because ENCODE K562 STARR-silencer annotations derive from the same WG-STARR experiment (Moore et al. 2026), benchmarking against orthogonal silencer screens, such as lentiviral ReSE or dedicated upstream MPRA silencer designs (Doni Jayavelu et al. 2020; Pang and Snyder 2020), will be required to disentangle true transcriptional silencing from post-transcriptional 3′-UTR effects.

Comparing the reporter models with ChromBPNet accessibility models also clarified how endogenous chromatin versus reporter constructs emphasize different TF functions (Sahu et al. 2022). Although MPRA and accessibility models shared a remarkably similar motif hierarchy, accessibility models uniquely recovered NFI (Adam et al. 2020) and assigned substantially greater normalized effect to architectural CTCF and pioneer-like GATA::TAL complexes (Owens et al. 2019; Yang et al. 2025; Hu et al. 2011), which are factors whose primary role in native chromatin involves nucleosome displacement or domain organization rather than autonomous transactivation of a minimal plasmid promoter. The two upstream MPRAs also differed in ways tied to chromatin integration: LentiMPRA captured stronger repression at REST motifs, consistent with REST recruiting histone-modifying corepressors on integrated chromatin templates (Zheng et al. 2009). Conversely, CTCF motifs had stronger activating effects in episomal MPRA than in LentiMPRA, possibly because promoter-proximal CTCF binding can boost transcription on plasmids whereas chromosomal integration also engages CTCF’s insulator function (Kubo et al. 2021; Huang et al. 2021; Bowers and Cockerill 2025). Together, these comparisons show that each assay emphasizes a different subset of regulatory mechanisms, from chromatin opening to promoter activation and chromatin-dependent repression.

How an input DNA library is fragmented and quantified also shapes what sequence models can learn. In the K562 ATAC-STARR dataset analyzed here, Tn5 tagmentation concentrated fragment boundaries right at open-chromatin summits (Buenrostro et al. 2015), leaving only 8% of overlapping fragments intact across summit-centered 200-bp windows and truncating composite TF motifs. Combined with lower library complexity, summit cleavage offers a parsimonious explanation for the weaker predictive performance and sparser motif recovery of this ATAC-STARR dataset relative to sheared WG-STARR, underscoring the need for library fragmentation strategies that keep regulatory motif combinations intact across open-chromatin summits.

Crucially, strong overall motif concordance between MPRA and chromatin accessibility did not translate into interchangeable GWAS variant prioritization. Despite widespread use of MPRAs to validate trait-associated variants (Ulirsch et al. 2016; Siraj et al. 2026; Tewhey et al. 2016), ChromBPNet accessibility models achieved the strongest enrichment for fine-mapped red blood cell GWAS variants at stringent cutoffs, followed by episomal MPRA, LentiMPRA, and STARR-seq. Biologically, many causal erythroid variants likely act primarily by altering nucleosome displacement and open chromatin via GATA::TAL, CTCF, or cooperating flanking motifs across kilobase-scale native sequence (captured by ChromBPNet’s 2,114-bp window), rather than by changing how strongly a short 200-bp insert drives a heterologous minimal promoter on its own (Catarino and Stark 2018; Mulvey et al. 2021). Methodologically, two additional factors warrant consideration: episomal MPRA’s advantage over LentiMPRA and STARR-seq may be reinforced by its GWAS-variant-enriched training library (Gosai et al. 2024; Siraj et al. 2026) (including potential locus familiarity under five-fold model averaging), whereas STARR-seq SNV sensitivity may be dampened by training on 100-bp region-aggregated coverage rather than discrete fragment barcoding. Finally, because this benchmark evaluated a single set of red blood cell GWAS traits in K562 cells against short-context accessibility models, broader evaluations across diverse complex traits, cell types, and sequence-to-omics models, including long-context architectures and models predicting nascent transcription or steady-state RNA expression (Avsec et al. 2021a, 2026; Linder et al. 2025; Cochran et al. 2024), will be needed to determine how generally this prioritization hierarchy holds.

At the same time, the shared motif grammar between accessibility and upstream MPRA creates an immediate practical opportunity for transfer learning. Pretraining ReporterNet on ATAC-seq ChromBPNet weights substantially boosted data efficiency on subsampled K562 MPRA libraries and three smaller STR MPRA datasets (Zhang et al. 2025b), enabling accurate recovery and base-resolution attribution of nonlinear STR copy-number effects. Because bulk and single-cell chromatin accessibility atlases now span hundreds of human and mouse cell states where large-scale MPRAs remain costly and resource-intensive (Lu et al. 2022; Zhang et al. 2021; Liu et al. 2019), accessibility-pretrained ReporterNet models could be used to design compact, high-value reporter libraries and iteratively refine predictions with experimental measurements.

Several limitations frame future work. First, because our cross-assay comparison analyzed one flagship ENCODE dataset per design in K562 cells, construct variables (insert position and integration) co-vary with core promoter identity (minimal promoters versus the plasmid ORI), input library composition (GWAS variants, annotated cCREs, sonicated DNA, or Tn5 fragments), insert length, and computational target definition. Controlled factorial libraries, such as downstream MPRAs that position elements 3′ of the polyadenylation signal outside the transcript (Tan et al. 2026) and systematic enhancer–promoter compatibility matrices (Bergman et al. 2022; Majchrzycka et al. 2025; Zabidi et al. 2015; Zhu et al. 2025), are needed to causally isolate positional, promoter, and RNA-stability mechanisms, while extending interpretation beyond open-chromatin peaks across multiple cell types will test generality. Second, statistical GWAS fine-mapping provides an indirect prioritization benchmark rather than ground-truth allelic effect sizes; integrating matched reporter predictions with endogenous high-throughput CRISPR interference and base- or prime-editing perturbations in hematopoietic cells (Fulco et al. 2019; Martin-Rufino et al. 2023; Morris et al. 2023; Acosta et al. 2025; Komor et al. 2016) will establish when episomal, integrated, and endogenous chromatin models converge and where native chromosomal context is indispensable.

## Methods

### Reporter assay datasets

We obtained one large-scale K562 dataset for each reporter assay. MPRA measurements came from Supplementary Table 2 of Gosai et al. (2024). For LentiMPRA, we used K562.tsv from the human_legnet repository (https://github.com/autosome-ru/human_legnet) and the corresponding genomic coordinates from the library design in Supplementary Table 3 of Agarwal et al. (2025).

We downloaded paired-end BAM files for all STARR-seq DNA and RNA replicates, aligned to GRCh38, from the ENCODE portal (https://www.encodeproject.org/) (Davis et al. 2018). From ENCODE, we obtained WG-STARR RNA (ENCSR661FOW; three replicates) and DNA (ENCSR870PYS; one input library) datasets (Dura et al. 2025), as well as ATAC-STARR RNA (ENCSR312UQM; four replicates) and DNA (ENCSR886XNQ; six replicates) datasets.

### STARR-seq processing

We filtered alignments with samtools (v1.21; Danecek et al. 2021) view -F 780 to remove unmapped reads, reads with unmapped mates, secondary alignments, and reads failing platform/vendor quality checks. We then required MAPQ ≥ 30 using samtools view -q 30.

We retained fragments of 250–500 bp for WG-STARR and 100–500 bp for ATAC-STARR, which contained more short fragments. WG-STARR DNA and RNA duplicates were retained because these libraries lacked unique molecular identifiers (UMIs). ATAC-STARR reads marked as duplicates were removed with samtools view -F 1024.

We called peaks on pooled RNA BAM files with pooled DNA BAM files as controls, using MACS3 v3.0.3 (Doherty et al. 2026): macs3 callpeak -f BAMPE -g hs -p pval --keep-dup all -B --SPMR --call-summits. Peaks were called at P < 10⁻⁵ for WG-STARR and at a relaxed threshold of P < 10⁻⁴ for ATAC-STARR, which yielded fewer peaks at the stricter cutoff. Fragment intervals were taken from name-sorted read pairs using bedtools (v2.30.0) bamtobed -bedpe, each running from the leftmost to the rightmost mate coordinate (Quinlan and Hall 2010). Whole-fragment coverage was computed with bedtools genomecov -bg on these intervals, and the bedGraph files were converted to BigWig with bedGraphToBigWig (v2.10). DNA and RNA replicates were merged separately: replicate signals were summed with wiggletools write_bg … sum, and the result was converted to BigWig with bedGraphToBigWig.

### ReporterNet architecture

ReporterNet is a CNN with residual connections adapted from BPNet (Avsec et al. 2021b). It predicts a single reporter activity value from a one-hot-encoded DNA sequence (A = [1,0,0,0], C = [0,1,0,0], G = [0,0,1,0], T = [0,0,0,1]). Sequence length is fixed for each assay but differs among assays.

We removed BPNet’s profile head to predict aggregate reporter activity, shortened its first convolutional kernel from 21 to 7 bp, and capped dilation rates at 32 to accommodate shorter inputs. Dropout between convolutional layers provided regularization.

We optimized the following architectural parameters using validation performance on fold 0 of the K562 MPRA dataset:

1. Convolutional layers. The model comprises nine 1D convolutional layers with ReLU activations and same-length padding: an initial layer (kernel size 7 bp) followed by eight dilated residual blocks (kernel size 3 bp), each with 512 filters and a residual skip connection.
2. Dilation. Across the eight residual blocks, dilation rates follow the schedule 2, 4, 8, 16, 32, 32, 32, and 32, expanding the effective receptive field across the input sequence.
3. Output. Global average pooling summarizes the 512-channel representation across the full input sequence, followed by a linear dense output layer predicting scalar reporter activity.

### ReporterNet training

We trained an independent model for each assay using a common core architecture. Models were trained with MSE loss, a batch size of 256, and the Adam optimizer (learning rate 5 × 10⁻⁴) for up to 80 epochs. We partitioned chromosomes into five cross-validation folds, applied random reverse-complement augmentation, and used early stopping when validation-set Pearson correlation failed to improve for 8 consecutive epochs. MPRA 200-bp inserts were padded with 200 bp of upstream and 200 bp of downstream plasmid sequence (600-bp total input), as described previously (Gosai et al. 2024). LentiMPRA 200-bp inserts were flanked by the fixed 15-bp upstream and downstream adaptors supplied with the dataset (230-bp total input) (Agarwal et al. 2025). Dropout after each convolutional layer was set to 0.1 for MPRA, WG-STARR, and ATAC-STARR, and 0.2 for the smaller LentiMPRA dataset.

For STARR-seq, we removed MACS3 peaks overlapping the ENCODE blacklist (https://www.encodeproject.org/files/ENCFF356LFX/) (Amemiya et al. 2019) and sampled GC-matched genomic non-peak regions as negative examples. Regions required total DNA base coverage of at least 500 for WG-STARR or 1,000 for ATAC-STARR. We trained on 500-bp genomic windows centered on peak summits or non-peak regions. The training target was log₂(RNA/DNA), computed from total base coverage in the central 100 bp after scaling each library by its total read count (library depth). We augmented inputs by random reverse complementation and positional jitter of up to 50 bp, and sampled peaks and non-peaks at a 2:1 ratio during training.

Exact chromosome splits, ordered dilation rates, batch sizes, and hyperparameters are specified in the ReporterNet repository (https://github.com/kundajelab/reporterNet/).

### ReporterNet benchmarking

#### DREAM-CNN, DREAM-RNN, and DREAM-Attn

We used the Random Promoter DREAM Challenge 2022 implementations (https://github.com/de-Boer-Lab/random-promoter-dream-challenge-2022/) (Rafi et al. 2025).

Following the tutorial for training DREAM-optimized models on MPRA data, we removed the rev channel and supplied only one-hot-encoded sequences. Models used default parameters for up to 80 epochs, with learning rates of 0.005 for DREAM-CNN and 0.001 for DREAM-Attn. DREAM-RNN was excluded from the final comparison because of training instability.

### Malinois and LegNet

We used the original implementations of Malinois (Gosai et al. 2024) and LegNet (Agarwal et al. 2025; Penzar et al. 2023), available at https://github.com/sjgosai/boda2 and https://github.com/autosome-ru/human_legnet, respectively. Both used default parameters. Malinois was trained for 60–200 epochs and LegNet for up to 20 epochs. Extending LegNet training to 80 epochs did not improve test performance.

All benchmark models used the same five chromosome-based cross-validation splits, one-hot-encoded inputs padded with fixed 200-bp flanks, and random reverse-complement augmentation.

### Tiling MPRA predictions

We downloaded the tiling MPRA dataset ENCFF167NRQ from ENCODE and retained fragments matching GRCh38. We predicted activity using fragment-centered windows of 200 bp for MPRA and LentiMPRA and 500 bp for WG-STARR and ATAC-STARR. Predictions were averaged across both sequence orientations and all five cross-validation models. Although the tiling MPRA experiment itself was excluded from training, chromosome X was included in the training splits of four of the five folds, so overlapping genomic sequences at the *GATA1* and *HDAC6* loci could appear in the training libraries of those folds.

### K562 ATAC-seq and DNase-seq ChromBPNet models

We downloaded five-fold bias-factorized K562 ChromBPNet models trained on ATAC-seq (ENCSR467RSV) and DNase-seq (ENCSR296UHQ) from the ENCODE portal, using the bias-corrected count head (which predicts natural-log total read counts across 2,114-bp inputs) for downstream attribution and scoring.

### Sequence interpretation and motif discovery

We calculated base-resolution ReporterNet contribution scores with DeepSHAP/DeepLIFT (Chen et al. 2022; Shrikumar et al. 2017; Lundberg and Lee 2017), using https://github.com/kundajelab/shap (Version 1). DeepLIFT compares neuron activations between input and reference sequences, then propagates these differences back through the network to assign contributions to individual bases. Each input was compared with 20 dinucleotide-shuffled reference sequences.

We defined a common set of 308,340 interpretation regions by combining ATAC-seq peaks (ENCSR868FGK) with DNase-seq peaks (ENCSR000EOT) that did not overlap them. We interpreted the ChromBPNet count head on 2,114-bp summit-centered sequences. To cover the same regions with ReporterNet, we tiled 200-bp windows at a 100-bp stride for MPRA and LentiMPRA, and 500-bp windows at a 250-bp stride for STARR-seq. Per-base contribution scores in overlapping tiled windows were averaged across windows and across all five cross-validation models.

We ran TF-MoDISco (Shrikumar et al. 2018) using tfmodisco-lite (v2.3.2; https://github.com/jmschrei/tfmodisco-lite/), on the central 500 bp of each interpretation region, allowing up to one million seqlets.

### Motif clustering

We retained TF-MoDISco patterns supported by at least 50 seqlets from the four ReporterNet and two ChromBPNet models. We clustered patterns using MotifCompendium (Deshpande et al. 2025), https://github.com/kundajelab/MotifCompendium/tree/main (commit e85202e), with a similarity threshold of 0.9, then manually grouped similar motifs missed by automated clustering. We annotated motifs using JASPAR (Ovek Baydar et al. 2026), HOCOMOCO (Vorontsov et al. 2024), and TOMTOM similarity searches (Gupta et al. 2007). Clusters supported by at least 500 seqlets were retained for downstream analyses and figures.

### Motif instance calling

We called motif instances from the peak-centered DeepSHAP/DeepLIFT scores using FiNeMo (https://github.com/kundajelab/Fi-NeMo (commit 34a1a00)). We supplied the clustered motifs, restricted calls to the central 500-bp window with -w 500, and set the L1 regularization parameter --global-lambda to 0.9.

### Native-sequence motif contribution scores and marginalized insertion effects

We calculated each motif’s native-sequence contribution score by summing the five-fold-averaged DeepSHAP/DeepLIFT scores over each FiNeMo-called genomic instance and averaging across all instances in each model. For the marginalized insertion effect, motif consensus sequences were derived from the MotifCompendium contribution-weight matrices using add_motif_strings(). Positions with total absolute contribution ≥ 1/L (L, motif length) were retained, and a base was called at a position when it accounted for ≥ 70% of the total absolute contribution there; positions failing this threshold were set to N. We generated 100 background sequences by randomly dinucleotide-shuffling a 2,114-bp non-peak genomic region (chr3:141,068,000–141,070,114). All models used the same 100 shuffled backgrounds, center-cropped to each model’s input length (200 bp for MPRA and LentiMPRA, 500 bp for STARR-seq, and 2,114 bp for ChromBPNet). Each motif consensus was substituted into the center of each background sequence (padded with assay-specific construct flanks for MPRA and LentiMPRA), and predictions were averaged across forward and reverse-complement orientations and all five cross-validation folds. The marginalized insertion effect was defined as the mean prediction after motif insertion minus the mean prediction for the unmodified backgrounds. For cross-assay comparisons, both native-sequence contribution scores and marginalized insertion effects were normalized within each model by dividing by the maximum absolute value across motifs.

### Comparisons across matched genomic regions

We obtained K562 MPRA coordinates from the ENCODE accessions listed in Supplementary Table 1 of Gosai et al. (2024) and LentiMPRA coordinates from Supplementary Table 3 of Agarwal et al. (2025). We retained sequences matching GRCh38 perfectly and used bedtools intersect to identify 2,709 regions with at least 80% reciprocal overlap between libraries. Both libraries tested 200-bp fragments, whose boundaries could differ. For STARR-seq, we measured activity in the central 40 bp of each 200-bp comparison window as log₂(RNA/DNA), analogous to the central 100-bp target window used for 500-bp training inputs.

We predicted activity for 200-bp MPRA and LentiMPRA windows centered on the overlapping fragments and 500-bp STARR-seq windows with the same center. To reduce dependence on STARR-seq flanking sequence, we generated 20 dinucleotide-shuffled versions of each 500-bp input, restored its central 200-bp in each background, and averaged the predictions. All predictions were averaged across the five cross-validation models. Because matched regions were not restricted to held-out chromosomes, these averages include models whose training chromosomes contain the evaluated regions.

### Predictions across cCRE classes

We obtained K562 cCRE annotations from ENCODE accession ENCFF286VQG and K562 annotated silencers (STARR-Silencers.Robust.bed) from SCREEN (https://screen.wenglab.org/downloads) (Moore et al. 2026), scoring all elements in each class. Elements ranged from 150 to 350 bp; elements shorter than 200 bp were symmetrically extended to a minimum core length of 200 bp for consistency with MPRA models. For MPRA and LentiMPRA, elements longer than 200 bp were scored using two 200-bp windows anchored at their start and end, and predictions were averaged. For ChromBPNet (2,114 bp) and STARR-seq (500 bp), we extracted the flanking genomic sequences needed to reach each model’s input length, independently dinucleotide-shuffled the left and right flanks 20 times while keeping the central core sequence intact, and averaged predictions across the 20 shuffled backgrounds. All predictions were averaged across five folds and both sequence orientations. To compare each regulatory class against 10,000 dinucleotide-shuffled cCRE background sequences (processed identically to the cCRE windows), we performed one-sided Mann–Whitney U tests (testing for higher activity in cCRE classes and lower activity in annotated silencers) with Benjamini–Hochberg false discovery rate correction across all assay–class comparisons (α = 0.05) and computed the rank-biserial correlation effect size as r = 2U / (n₁n₂) − 1, where positive values indicate higher predicted activity than background and negative values indicate lower activity. For motif analysis of the upper mode of the bimodal promoter-like (PLS) distribution, we selected elements with predicted activity ≥ 4 in MPRA and ≥ 0.2 in LentiMPRA based on visual inspection of the distributions.

### Variant effect benchmarking

We downloaded statistically fine-mapped blood-trait GWAS variants (compiled from UK Biobank, FinnGen, and Biobank Japan) from https://www.synapse.org/Synapse:syn59449898/wiki/628018 (Kanai et al. 2021; Pampari et al. 2025). For each variant, we centered the reference (ref) and alternative (alt) alleles within each model’s genomic input window (padded with fixed plasmid or adaptor flanks for MPRA and LentiMPRA) and averaged predicted activity across forward and reverse-complement orientations within each fold. Because ReporterNet directly predicts log₂(RNA/DNA), per-fold allelic effect scores were computed as the difference f(alt) − f(ref) and then averaged across the five cross-validation folds; for ChromBPNet, we used the five-fold-averaged bias-corrected count-head log₂ fold-change (LFC) scores between alt and ref alleles. These averages include folds whose training chromosomes contain the scored variants.

We evaluated variant prioritization by measuring enrichment for fine-mapped variants among variants with large absolute predicted LFC. For each variant, we used its maximum posterior inclusion probability (obs.maxPIP) across the fine-mapped red blood cell traits. Let N denote the total number of scorable variants evaluated across all models (including variants without fine-mapping PIPs, which were retained when computing predicted-effect percentile cutoffs and genome-wide background rates). Across maxPIP thresholds t and predicted-effect percentile cutoffs p (spanning the top 0.5% to 20% of absolute predicted LFCs), we defined:

● Finemapped_t_: the set of variants with maxPIP ≥ t.
● Score_p_: the set of variants with an absolute predicted effect size at or above the pth percentile.
● Observed_t,p_ = Finemapped_t_ ∩ Score_p_: the set of variants satisfying both criteria.

Letting |·| denote set cardinality, the expected overlap under independence is:

Expected_t,p_ = (|Finemapped_t_| / N) × |Score_p_|

and the enrichment is:

Enrichment_t,p_ = |Observed_t,p_| / Expected_t,p_

To summarize prioritization across maxPIP thresholds at each effect-size cutoff (**Figure 6b**), we computed the area under the enrichment curve using trapezoidal integration of enrichment over the evaluated non-missing maxPIP values.

To interpret top-scoring variants, we took the union of variants in the top 0.5% of absolute predicted effect sizes across the six models, computed five-fold-averaged DeepSHAP/DeepLIFT contribution scores for both alleles, and ran FiNeMo (--global-lambda 0.9) on the allele with higher predicted activity to call catalog motifs overlapping the variant position.

### Subsampling and transfer learning

We randomly subsampled the K562 MPRA dataset across multiple sample sizes and compared three models on identical subsamples and held-out chromosome test sets across five cross-validation folds: standard ReporterNet (7-bp first-layer kernel) trained from scratch, a 21-bp first-layer-kernel ReporterNet trained from scratch (using the same 512 filters, eight dilated residual layers and training hyperparameters), and the same 21-bp-kernel ReporterNet initialized from K562 ATAC-seq ChromBPNet weights. For transfer learning, we copied weights from the matching cross-validation fold of the bias-corrected ChromBPNet model (ensuring that held-out test chromosomes were excluded from both pretraining and evaluation) into the first convolutional layer, all eight dilated residual blocks, and the linear output layer (initialized from ChromBPNet’s log-count head). All layers were then fine-tuned end-to-end without freezing using MSE loss on the reporter activity target.

### STR MPRA datasets

We obtained STR MPRA measurements from Zhang et al. (2025b) and trained ReporterNet with and without ChromBPNet weight initialization on the hSTR2 and dpSTR (deep perturbation of STRs) libraries in HEK293T cells and the dpSTR library in HeLa-S3 cells. Models were trained across five chromosome-based cross-validation folds to predict log₂(RNA/DNA), with inserts padded by 500-bp upstream and downstream plasmid backbone flanks. For zero-shot ChromBPNet evaluation without STR MPRA fine-tuning, STR library sequences were embedded in 20 dinucleotide-shuffled 2,114-bp non-peak backgrounds and bias-corrected log-count predictions were averaged across backgrounds and both sequence orientations on each held-out test fold. Pretraining used HeLa-S3 ATAC-seq ChromBPNet models for the HeLa-S3 dpSTR library (within-cell-line transfer) and HEK293 ATAC-seq ChromBPNet models for the HEK293T hSTR2 and dpSTR libraries (transfer between related cell lines), matching the held-out chromosome splits between pretraining and fine-tuning.

### ChromBPNet models in HeLa-S3 and HEK293

We downloaded pretrained HeLa-S3 ATAC-seq ChromBPNet models from ENCODE (ENCSR098ONJ). We trained five-fold HEK293 ChromBPNet models on ATAC-seq data from the 4DN Data Portal (4DNES694VKB2) (Reiff et al. 2022; Zou et al. 2022), using default parameters and the pretrained K562 bias model from the ChromBPNet repository (https://github.com/kundajelab/chrombpnet) (Pampari et al. 2025).

### Use of AI tools

All text was drafted by the authors. OpenAI GPT-6 Astra, Google Gemini Carbon, and Google Gemini Pro were used for language editing and code development. Anthropic Claude Opus 5 was used to audit analysis code against the manuscript text, assist with layout and styling of schematic diagrams, and update and run existing plotting scripts to render figure panels from the underlying data. All analyses, scripts, and figures were designed, executed, and verified by the authors, who take full responsibility for the contents of this manuscript.

### Software availability

Code for training ReporterNet and reproducing the figures is available at https://github.com/kundajelab/reporterNet/.

## Data Access

The cCRE predictions, variant effect scores, variant SHAP contribution scores, motif summary tables (counts and effects), and models trained on the STR library are available on Synapse at https://www.synapse.org/Synapse:syn78893428/files/.

Training data, chromosome cross-validation splits, ReporterNet models, predictions, SHAP scores and motif calls for each assay are available through ENCODE: MPRA, ENCSR701UIV; LentiMPRA, ENCSR149OFN; WG-STARR, ENCSR375XWZ; and ATAC-STARR, ENCSR204SXE.

## Competing Interest Statement

A.K. is on the scientific advisory boards of Immunera, TensorBio, and Cleria Health; is a consultant for Bristol Myers Squibb and Inari; was a consultant for Illumina; and holds financial stakes in Immunera, TensorBio, Cleria Health, Deep Genomics, Immunai, and Freenome. Z.C. declares no competing interests.

## Acknowledgments

Z.C. was supported by a Stanford Graduate Fellowship. This work was supported by National Institutes of Health grants U01HG009431, U01HG012069, and U24HG012343 awarded to A.K. We thank Salil Deshpande for feedback on the manuscript, Aman Patel for assistance with model uploads, Rodrigo Castro for discussions of model architecture, and Keith Siklenka for help with the STARR-seq data. We thank all members of the ENCODE consortium for generating and sharing the data used in this project. Some of the computing for this project was performed on the Stanford Sherlock cluster. We would like to thank Stanford University and Stanford Research Computing for providing computational resources and support that contributed to these research results.

## Author Contributions

Z.C. and A.K. conceived the project. Z.C. processed data, wrote software, developed models, and performed all analyses presented in this work. Z.C. drafted all figures and the manuscript with input from A.K. Z.C. and A.K. jointly edited and approved the final manuscript.

## Notes

https://github.com/kundajelab/reporterNet/

https://www.synapse.org/Synapse:syn78893428/files/

https://www.encodeproject.org/annotations/ENCSR701UIV/

https://www.encodeproject.org/annotations/ENCSR149OFN/

https://www.encodeproject.org/annotations/ENCSR375XWZ/

https://www.encodeproject.org/annotations/ENCSR204SXE/

