## Supplementary Information for "ReporterNet reveals sequence features underlying reporter assay differences and regulatory variant effects"

* Corresponding author: akundaje@stanford.edu


### Supplemental information

| Assay | Input source | Test sequence length | Construct context | Test sequence position relative to the promoter |
| --- | --- | --- | --- | --- |
| MPRA | Synthesized library designed mainly to test common variants associated with complex traits (Gosai et al. 2024; Siraj et al. 2026) | 200 bp | Episomal | Upstream |
| LentiMPRA | Synthesized library of annotated cCREs (Agarwal et al. 2025) | 200 bp | Integrated | Upstream |
| WG-STARR | Randomly sonicated genomic fragments (Dura et al. 2025) | Variable (filtered to 250–500 bp) | Episomal | Downstream |
| ATAC-STARR | Tn5-generated ATAC-seq fragments | Variable (filtered to 100–500 bp) | Episomal | Downstream |

**Supplemental Table S1. K562 reporter assay datasets used in this study**. Dataset sources and construct details: episomal MPRA (200-bp discrete barcode-linked $\log_2$(RNA/DNA) targets (Gosai et al. 2024; Siraj et al. 2026)), LentiMPRA (200-bp discrete barcode-linked $\log_2$(RNA/DNA) targets (Agarwal et al. 2025)), WG-STARR (ENCSR661FOW RNA, ENCSR870PYS DNA (Dura et al. 2025); 500-bp windows predicting central 100-bp library-normalized $\log_2$(RNA/DNA) coverage), and ATAC-STARR (ENCSR312UQM RNA, ENCSR886XNQ DNA; 500-bp windows predicting central 100-bp library-normalized $\log_2$(RNA/DNA) coverage).

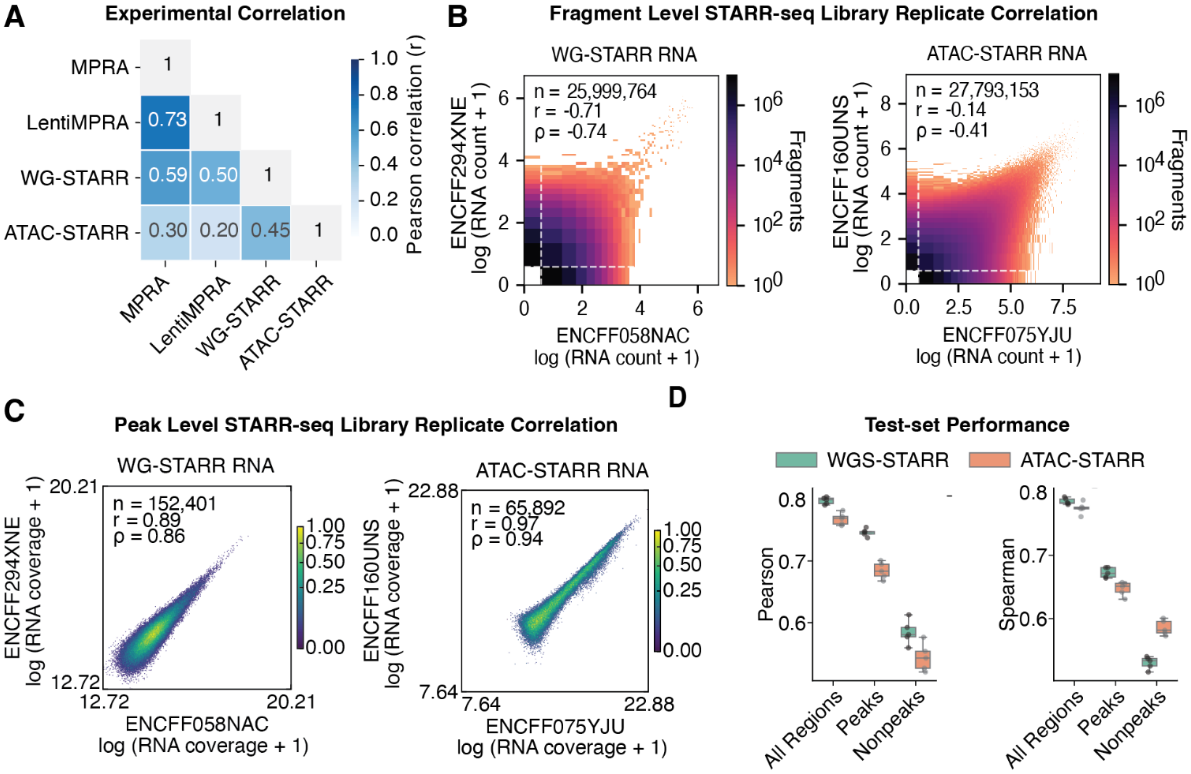


**Supplemental Figure S1. Experimental concordance and predictive performance.**

**(a)** Pairwise Pearson correlations between measured activities for matched overlapping regions across four reporter assays.

**(b)** RNA replicate correlations for WG-STARR (left) and ATAC-STARR (right) fragments within 500 bp of RNA peak summits. 2D histograms of log(RNA count + 1) between replicates; color indicates the number of fragments per bin (log scale). Fragments are defined by exact genomic coordinates; chr1:2–202 and chr1:3–203, for example, are distinct fragments. Pearson r and Spearman ρ are shown**.**

**(c)** RNA replicate correlations after peak-level aggregation for WG-STARR (left) and ATAC-STARR (right). Per-base RNA coverage was summed over summit ± 250 bp (500 bp) to give one value per peak per replicate. Each axis is a single, unmerged replicate (ENCODE accession shown). Values are raw summed coverage.

**(d)** Pearson and Spearman correlations on held-out chromosomes across five folds for WG-STARR (green) and ATAC-STARR (orange), evaluated over all regions, peaks, and non-peaks.

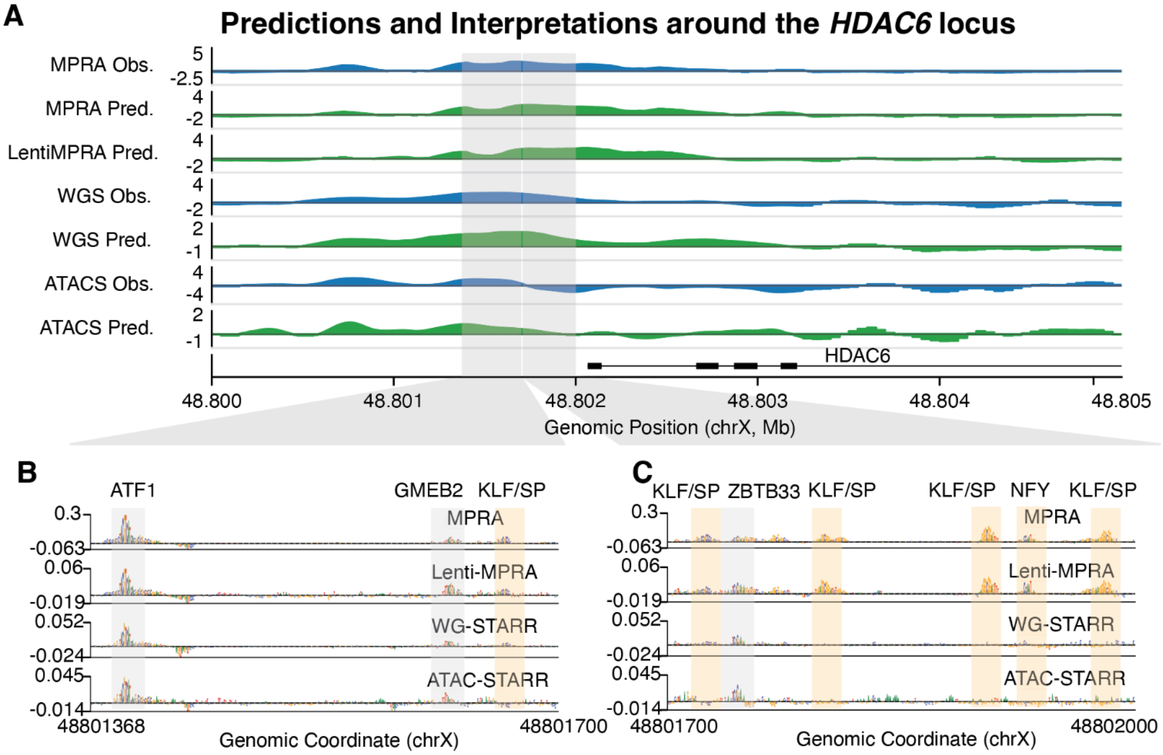


**Supplemental Figure S2. Predictions and sequence contributions at *HDAC6*.**
**(a)** Measured activity (blue) and predicted activity (green) across tiled regions at *HDAC6*. MPRA measurements come from a K562 tiling experiment not used for training. Gray boxes mark regions interpreted in panels b–c. WGS and ATACS denote WG-STARR and ATAC-STARR. MPRA and LentiMPRA measurements and predictions were robustly normalized; STARR-seq signals were normalized by RNA and DNA library read depths.
**(b–c)** Base-resolution contribution scores from DeepSHAP/DeepLIFT (Shrikumar et al. 2017). Shaded boxes mark motifs; yellow boxes highlight differences across assays.

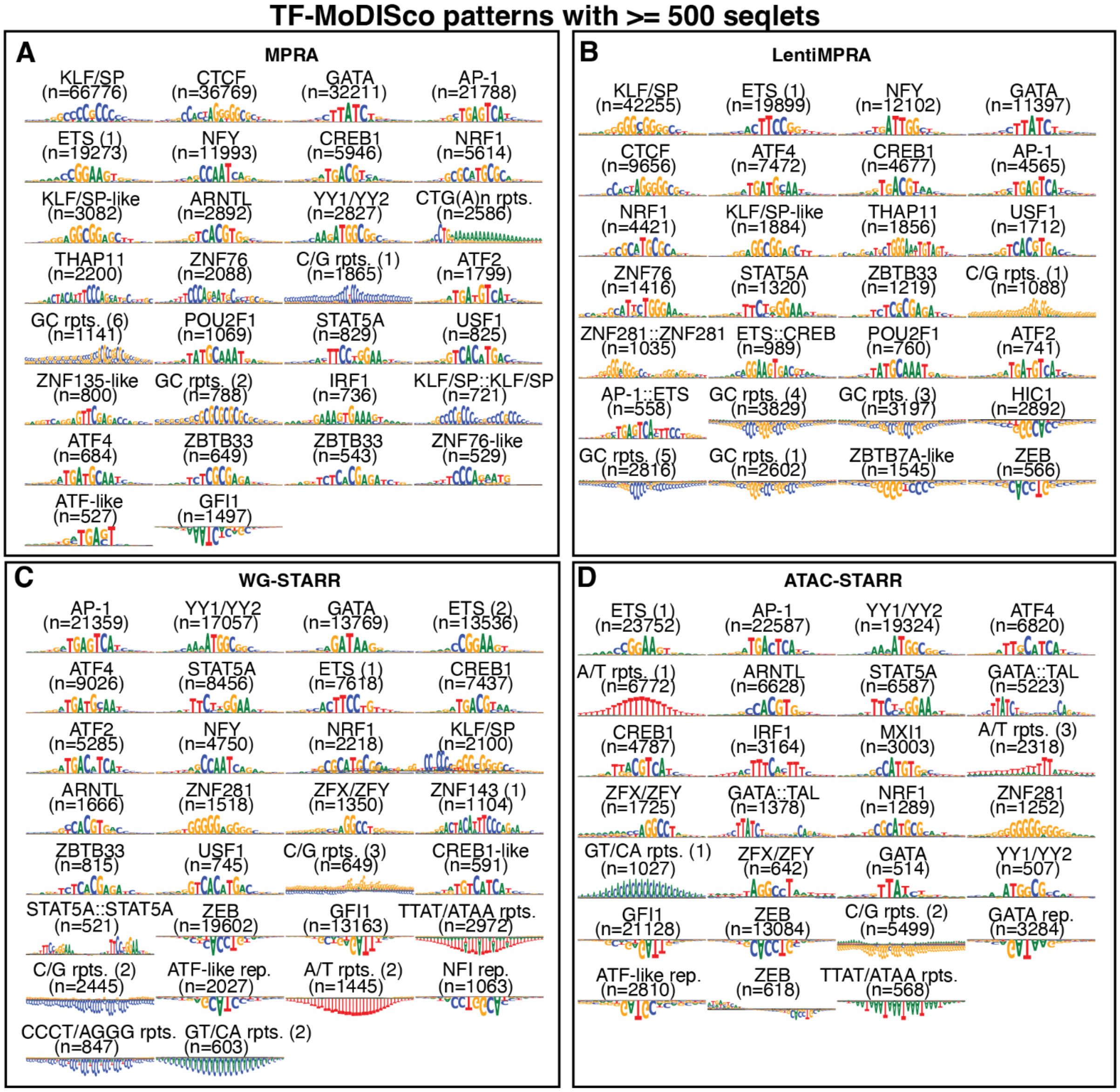


**Supplemental Figure S3. Motifs discovered by TF-MoDISco (Shrikumar et al. 2018).** Logos and seqlet counts (n) are shown for motifs supported by at least 500 seqlets in each model.

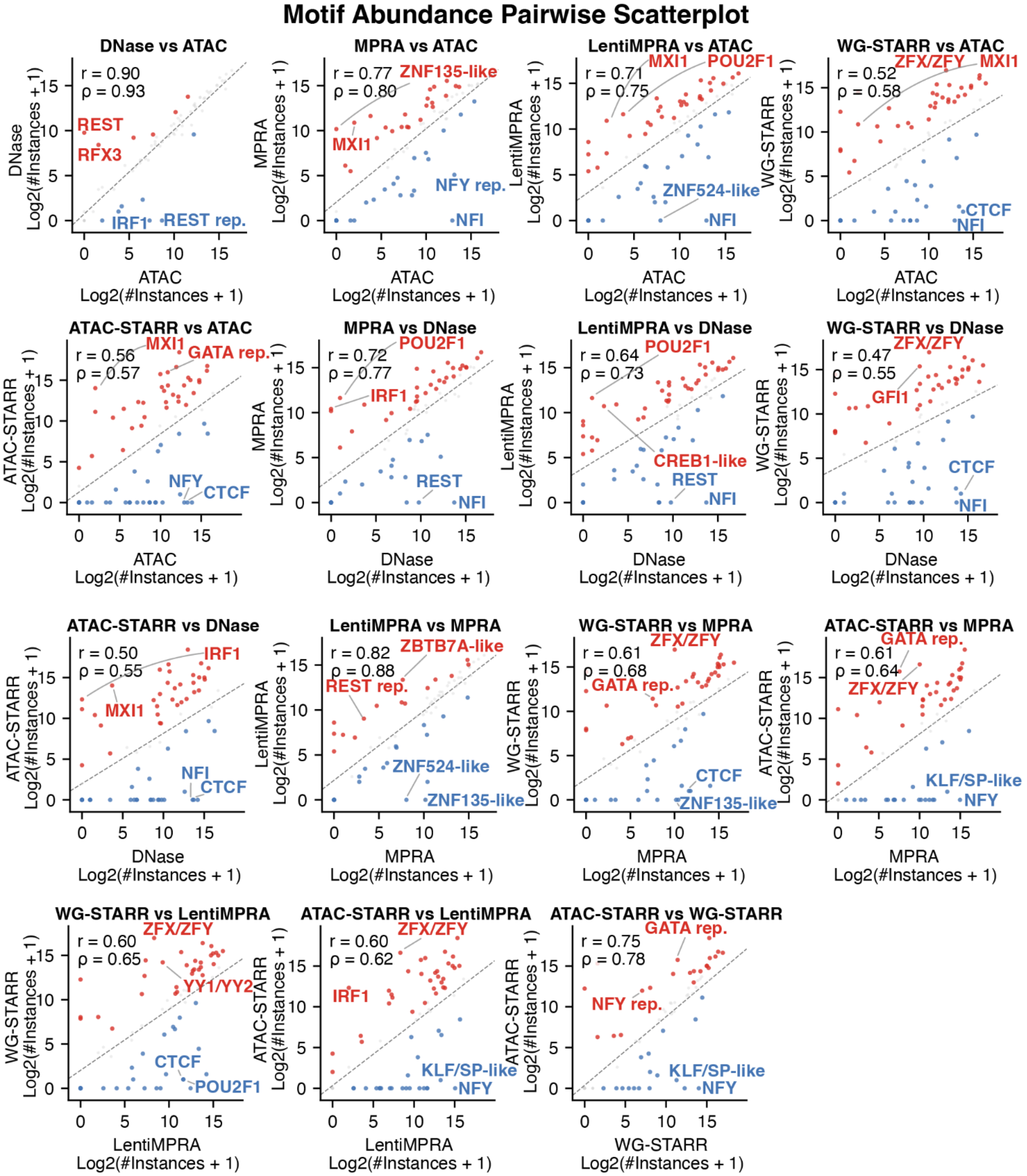


**Supplemental Figure S4. Pairwise comparisons of motif-instance abundance.** Each point represents a motif, with $\log_2(\text{abundance} + 1)$ compared across all pairs of ATAC, DNase, MPRA, LentiMPRA, WG-STARR, and ATAC-STARR models. Dashed black lines show linear regression fits. Pearson $r$ and Spearman $\rho$ appear in each panel. Points are colored by their deviation from the fit: gray, near the fit; red, greater abundance in the y-axis model; blue, greater abundance in the x-axis model. The most divergent non-repeat motifs are labeled. rep., repressor.

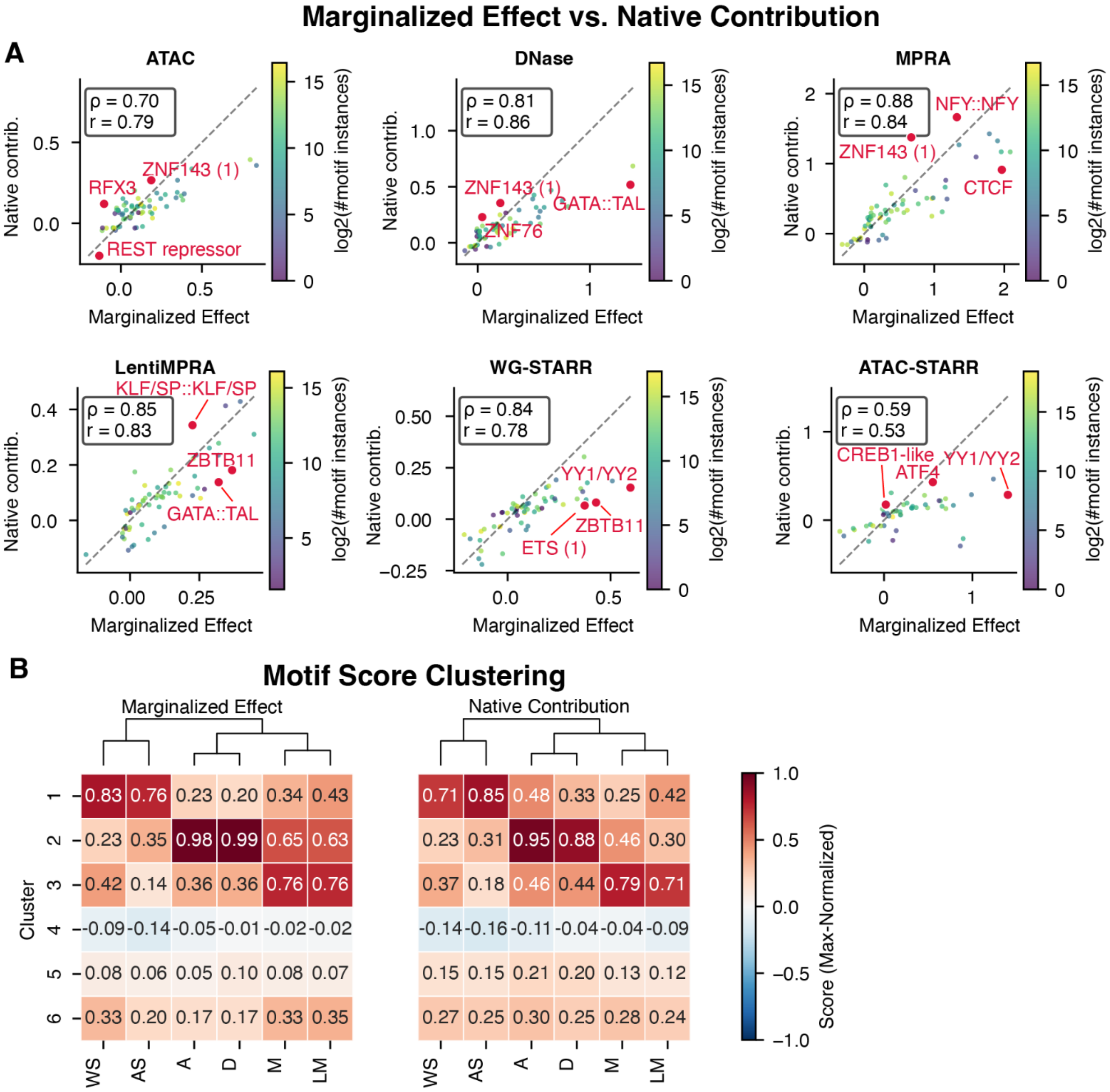


**Supplemental Figure S5. Motif insertion effects and native-sequence contribution scores.**
**(a)** Comparisons of the two quantities, with points colored by log-transformed motif-instance counts. Dashed lines indicate equal values. Pearson r and Spearman ρ are shown, and the three most divergent non-repeat motifs are labeled.
**(b)** Mean marginalized insertion effects (left) and native-sequence contribution scores (right) for motif clusters across WG-STARR (WS), ATAC-STARR (AS), ATAC (A), DNase (D), MPRA (M), and LentiMPRA (LM). Values were normalized to the maximum absolute value within each assay for clustering.

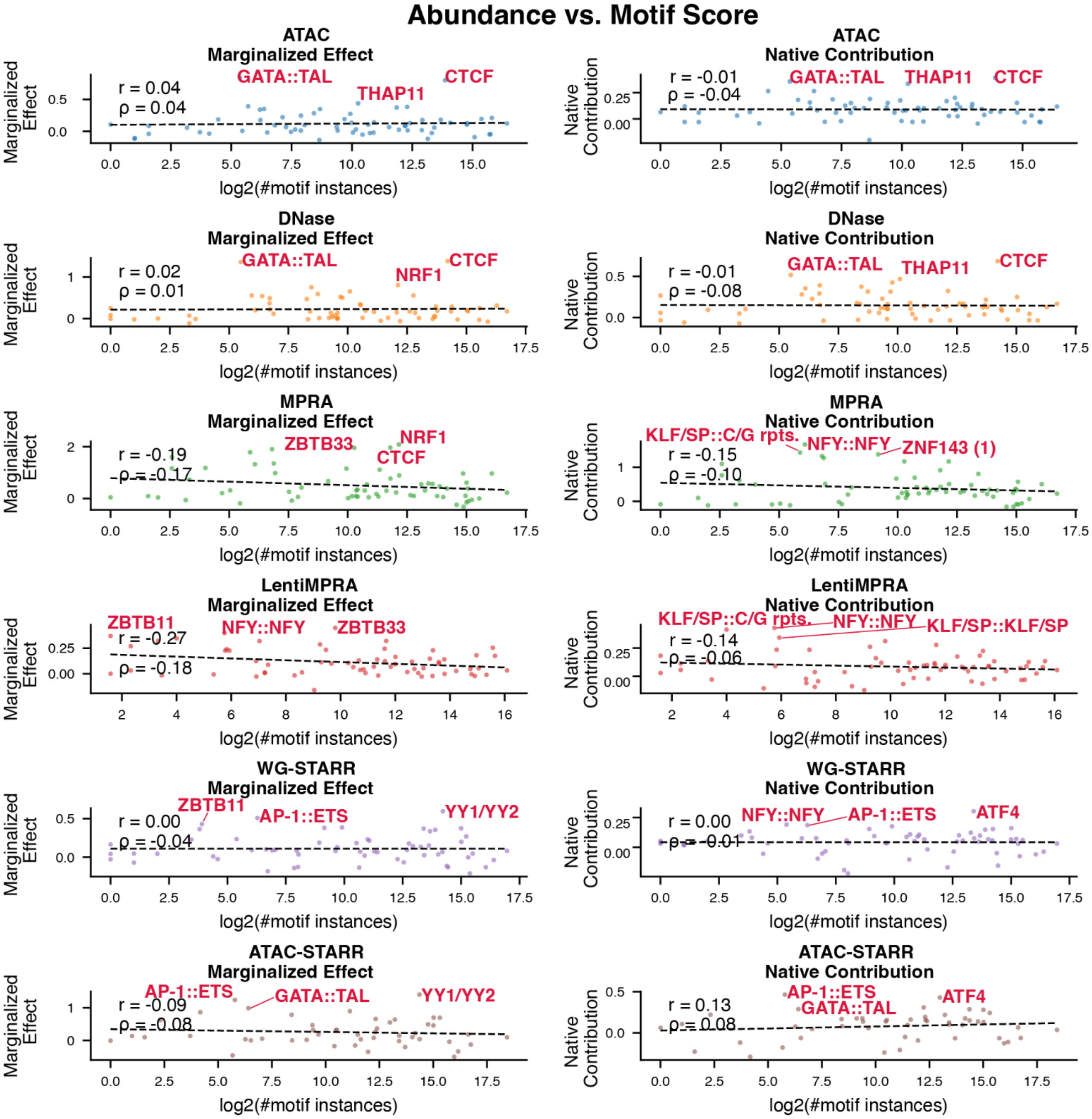


**Supplemental Figure S6. Motif abundance versus insertion effects and contribution scores.** Each point represents a motif, comparing its log-transformed instance count with its marginalized insertion effect (left) or native-sequence contribution score (right) in ATAC, DNase, MPRA, LentiMPRA, WG-STARR, and ATAC-STARR models. Dashed black lines show linear regression fits; Pearson $r$ and Spearman $\rho$ are reported. The three non-repeat motifs with the highest positive marginalized effect or native contribution are labeled.

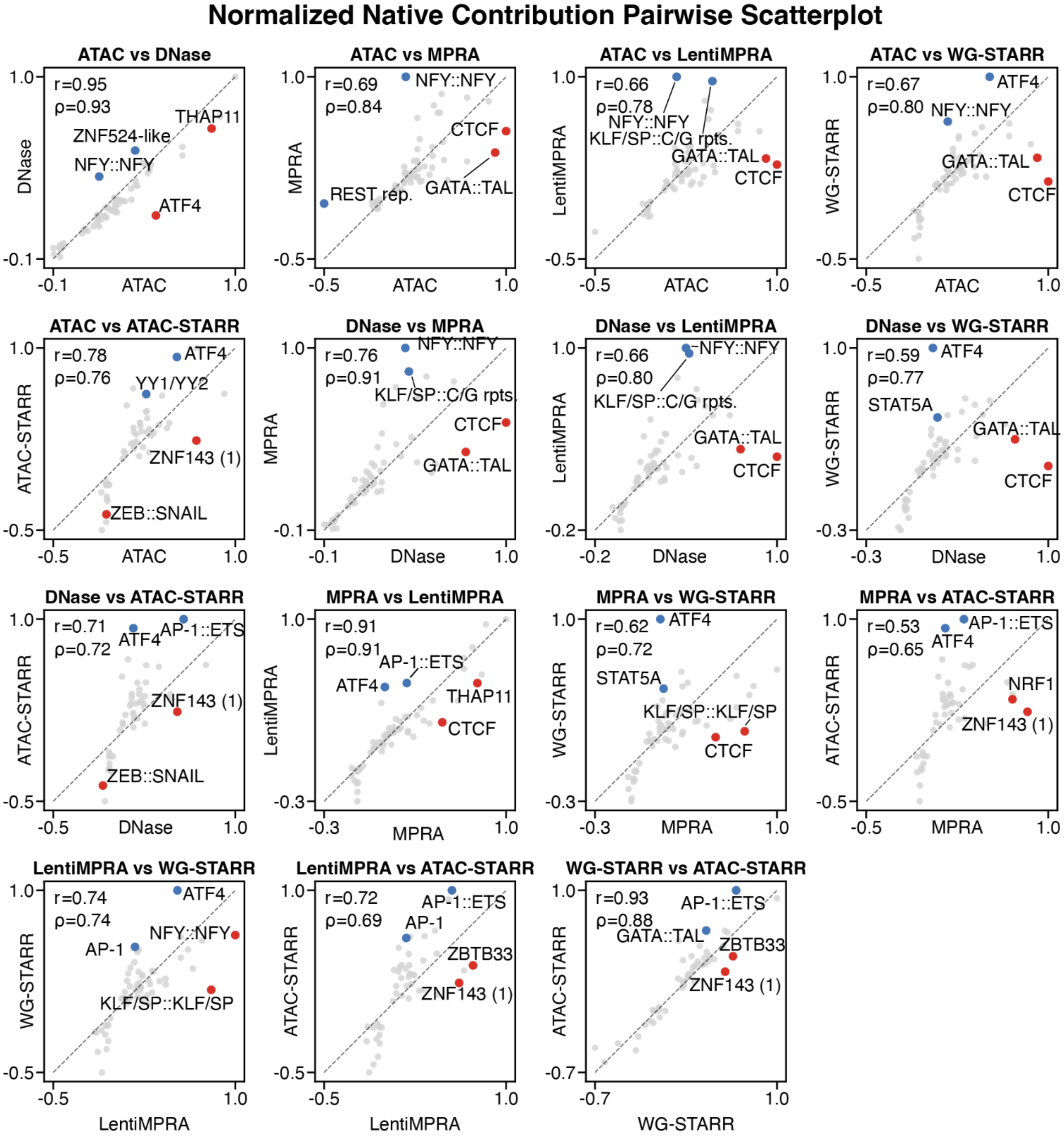


**Supplemental Figure S7. Pairwise comparisons of native-sequence motif contribution scores.** Each point represents a motif. Scores were normalized to the maximum absolute value within each assay and compared for all pairs of ATAC, DNase, MPRA, LentiMPRA, WG-STARR, and ATAC-STARR models. Dashed lines indicate equal scores. Red and blue points have greater normalized scores in the x-axis and y-axis models, respectively. Pearson $r$ and Spearman $\rho$ are reported; the most divergent non-repeat motifs are labeled.

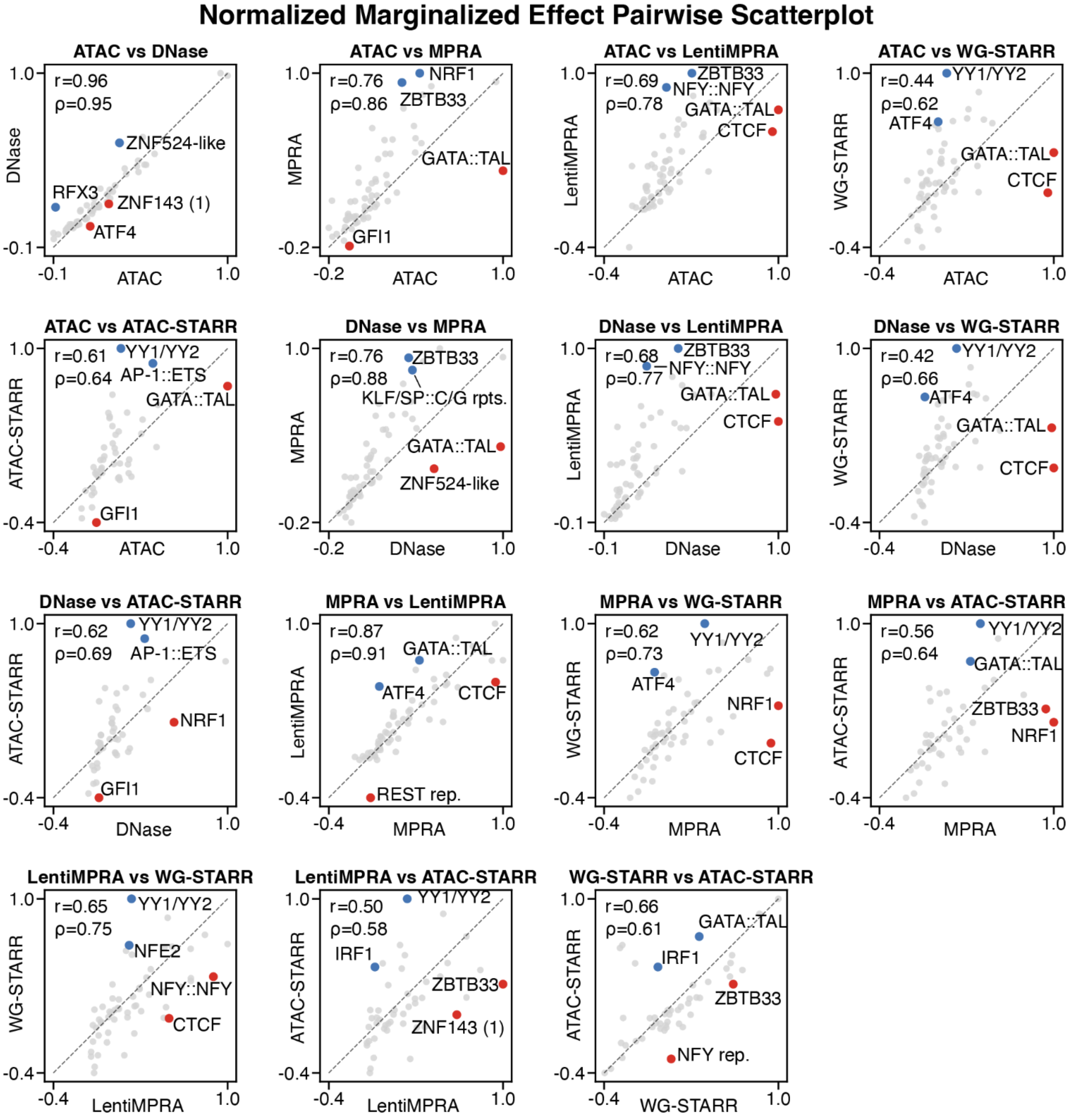


**Supplemental Figure S8. Pairwise comparisons of marginalized motif insertion effects.** Each point represents a motif. Effects were normalized to the maximum absolute value within each assay and compared for all pairs of ATAC, DNase, MPRA, LentiMPRA, WG-STARR, and ATAC-STARR models. Dashed lines indicate equal effects. Red and blue points have greater normalized effects in the x-axis and y-axis models, respectively. Pearson $r$ and Spearman $\rho$ are reported; the most divergent non-repeat motifs are labeled.

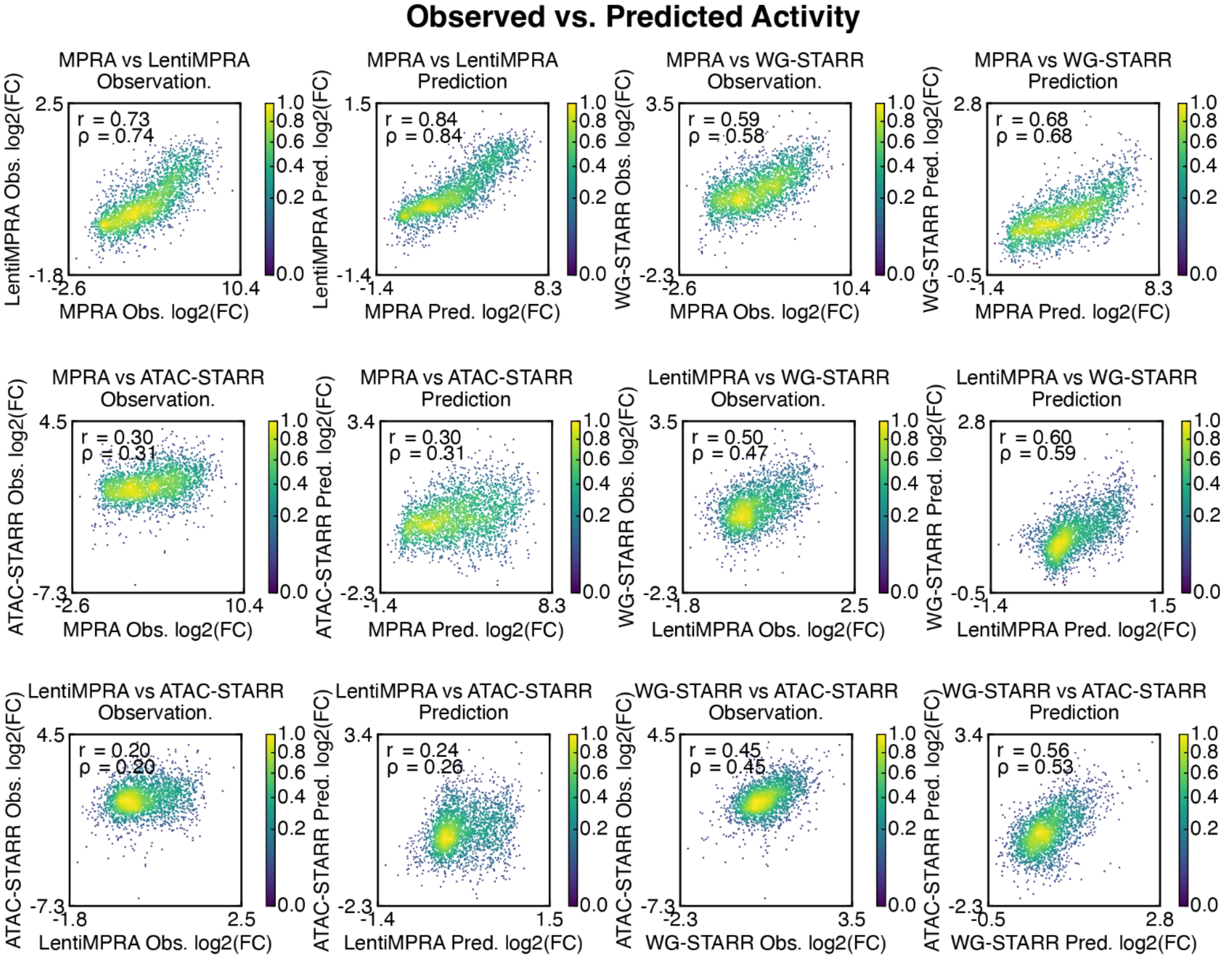


**Supplemental Figure S9. Cross-assay comparisons across matched genomic regions.** Scatter plots compare measured (left) or predicted (right) $\log_2$ reporter activity for all six pairs of MPRA, LentiMPRA, WG-STARR, and ATAC-STARR assays. Color indicates point density from low (purple) to high (yellow). Pearson r and Spearman ρ are reported in each panel.

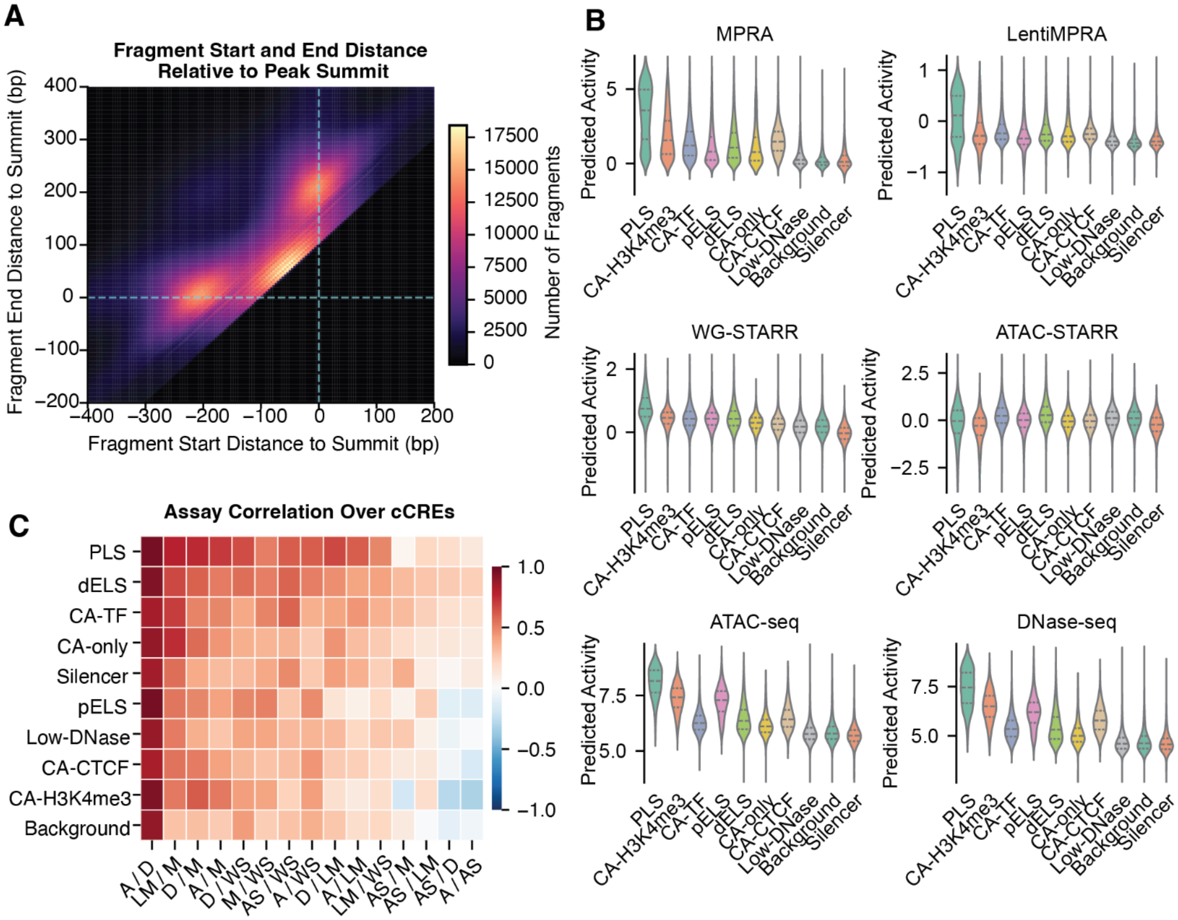


**Supplemental Figure S10. ATAC-STARR fragment endpoints and cCRE predictions.**

**(a)** Start and end positions of fragments in the ATAC-STARR DNA library ENCFF196TXI relative to ATAC-seq peak summits. Axes show distances from the summit ($x = 0$, $y = 0$); color indicates fragment density. Concentration near either axis indicates that fragment starts or ends fall near summits.

**(b)** Predicted activity across ENCODE cCRE classes (Moore et al. 2026) and backgrounds for MPRA, LentiMPRA, WG-STARR, ATAC-STARR, ATAC, and DNase models. Dashed lines indicate quartiles. PLS, promoter-like; pELS, proximal enhancer-like; dELS, distal enhancer-like; CA-H3K4me3, accessible with H3K4me3; CA-TF, accessible with TF binding; CA-only, accessible only; CA-CTCF, accessible with CTCF; Low-DNase, low DNase signal; Background, dinucleotide-shuffled sequences; Silencer, annotated silencers.

**(c)** Pairwise prediction correlations within cCRE classes. A, ATAC; D, DNase; LM, LentiMPRA; M, MPRA; AS, ATAC-STARR; WS, WG-STARR.

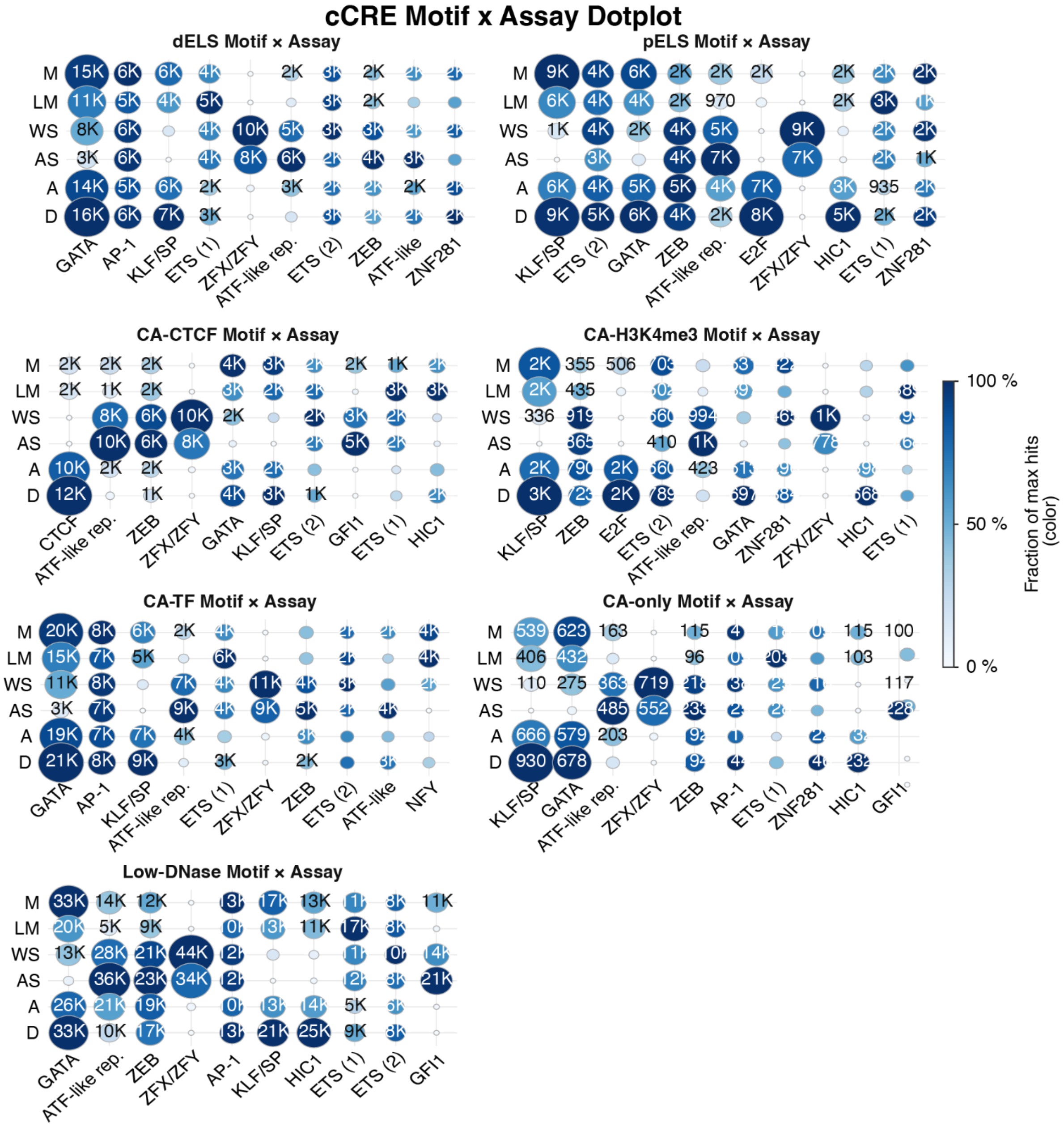


**Supplemental Figure S11. Motif abundance across cCRE classes.** Dot plots show the ten most abundant motifs in sequences overlapping each cCRE class across ATAC (A), DNase (D), LentiMPRA (LM), MPRA (M), ATAC-STARR (AS), and WG-STARR (WS) models. Dot size indicates instance count; color indicates that count relative to its maximum across models for the same motif.

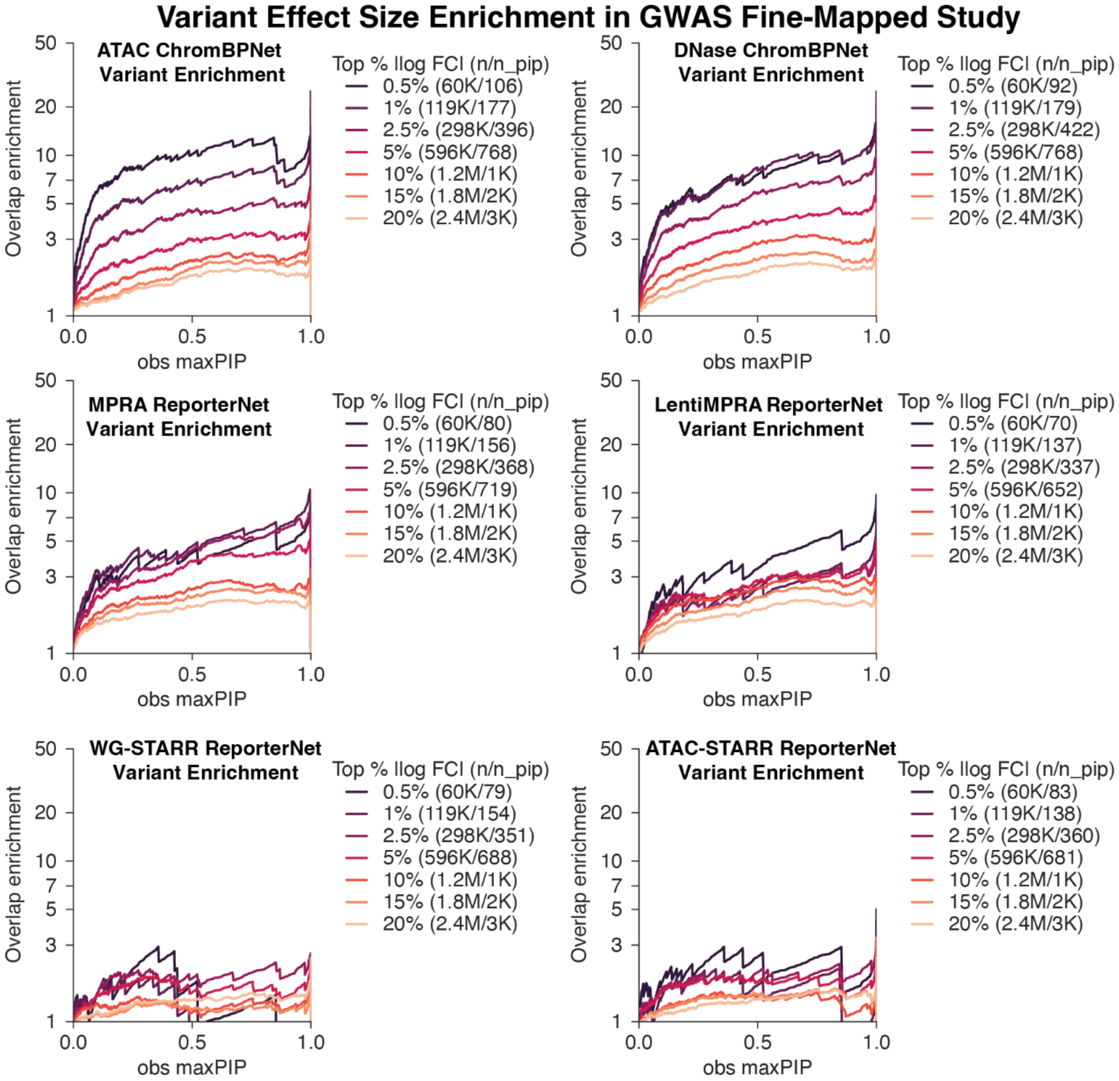


**Supplemental Figure S12. Enrichment for fine-mapped GWAS variants among highly scored variants.** Enrichment is plotted on a log scale against the observed maximum PIP threshold. Lines show absolute predicted-effect cutoffs from the top 0.5% to the top 20%. Legends report the cutoff, total selected variants (n), and selected variants with valid PIPs (n_pip). Panels show the ATAC and DNase ChromBPNet models and the MPRA, LentiMPRA, WG-STARR, and ATAC-STARR ReporterNet models.

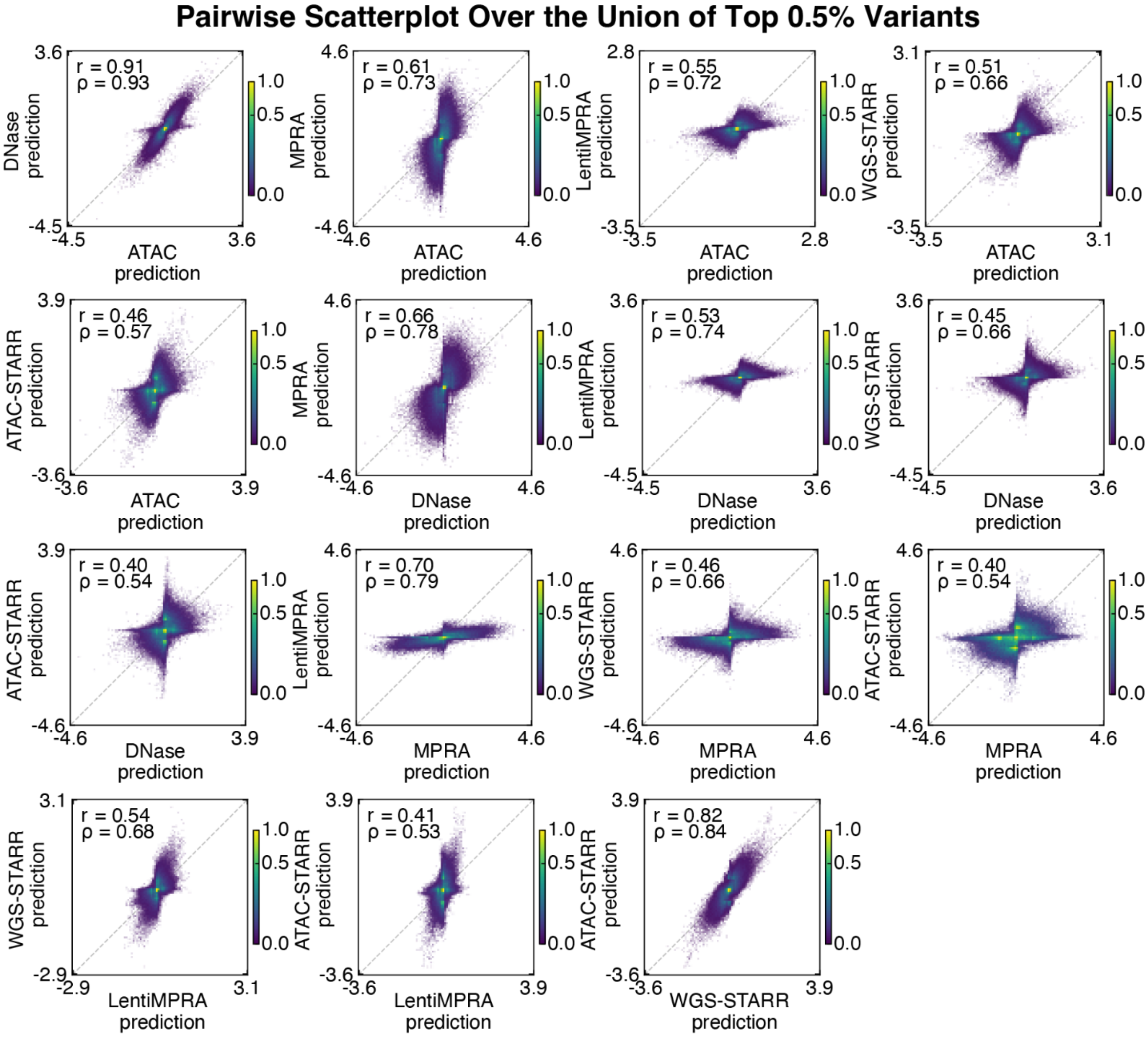


**Supplemental Figure S13. Pairwise comparisons of predicted variant effects.** Scatter plots compare predicted $\log_2$ activity changes between alternative and reference alleles across ReporterNet and ChromBPNet models. Variants are the union of those in the top 0.5% of absolute predicted effects for at least one model. Color indicates point density from low (purple) to high (yellow). Pearson $r$ and Spearman $\rho$ are reported.

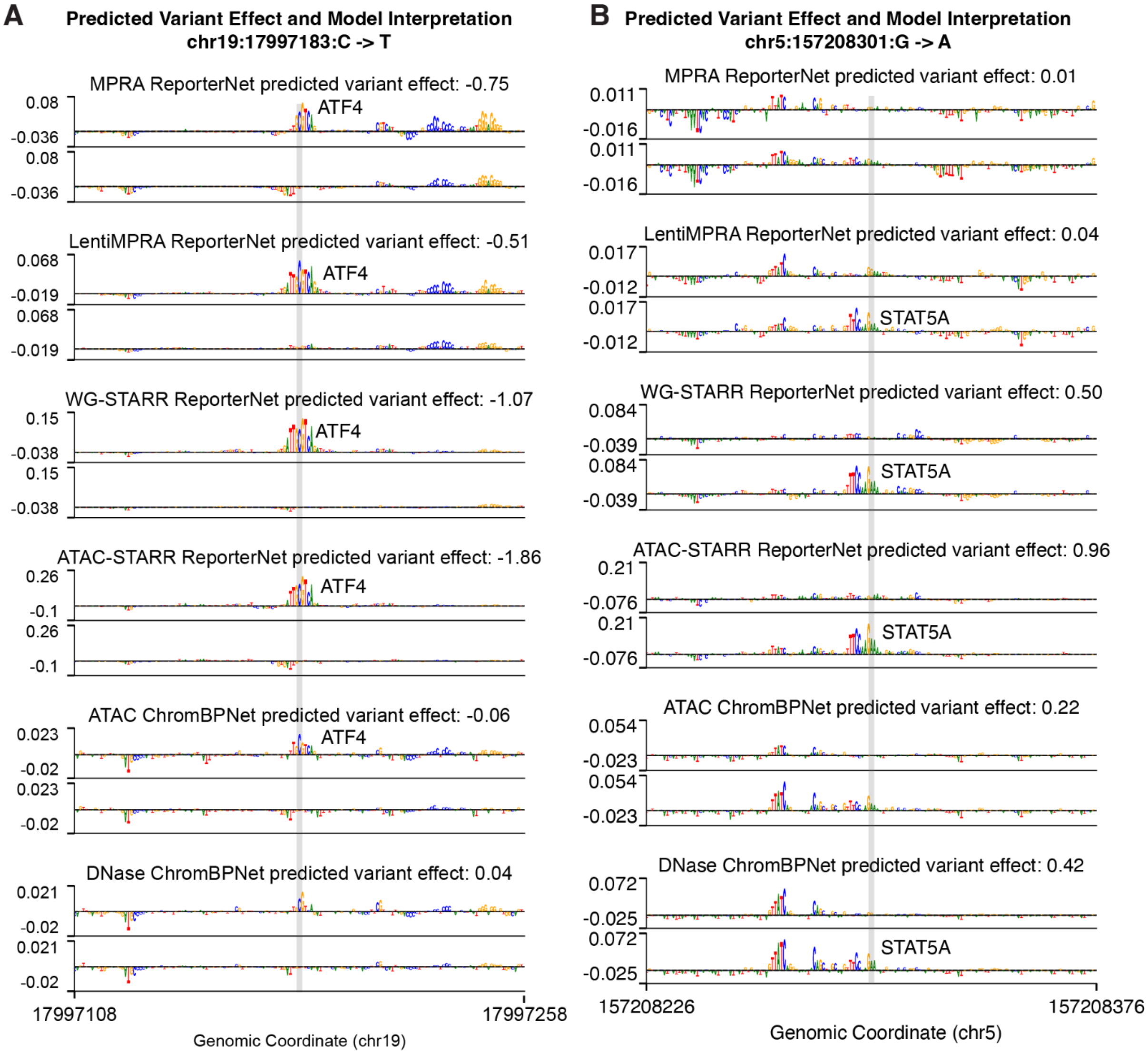


**Supplemental Figure S14. Variant predictions and sequence contributions at (a) chr19:17997183:C→T and (b) chr5:157208301:G→A.** Predicted effects are annotated above contribution tracks for MPRA, LentiMPRA, WG-STARR, ATAC-STARR, ATAC, and DNase models, from top to bottom. For each model, the top track shows the reference allele and the bottom track shows the alternative allele. Annotations mark motif changes; gray vertical bars mark the variant positions.

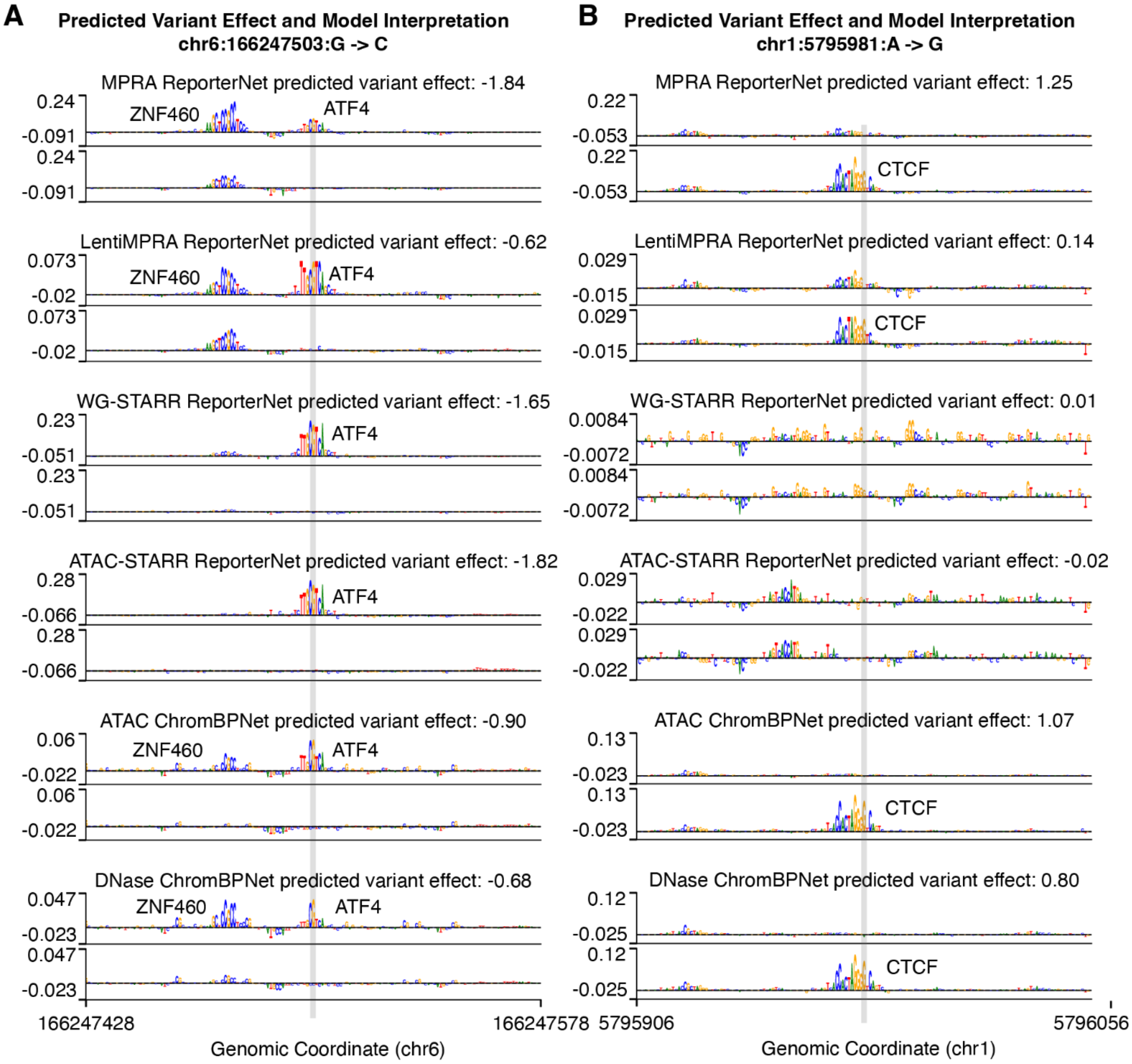


**Supplemental Figure S15. Variant predictions and sequence contributions at (a) chr6:166247503:G→C and (b) chr1:5795981:A→G.** Predicted effects are annotated above contribution tracks for MPRA, LentiMPRA, WG-STARR, ATAC-STARR, ATAC, and DNase models, from top to bottom. For each model, the top track shows the reference allele and the bottom track shows the alternative allele. Annotations mark motif changes; gray vertical bars mark the variant positions.

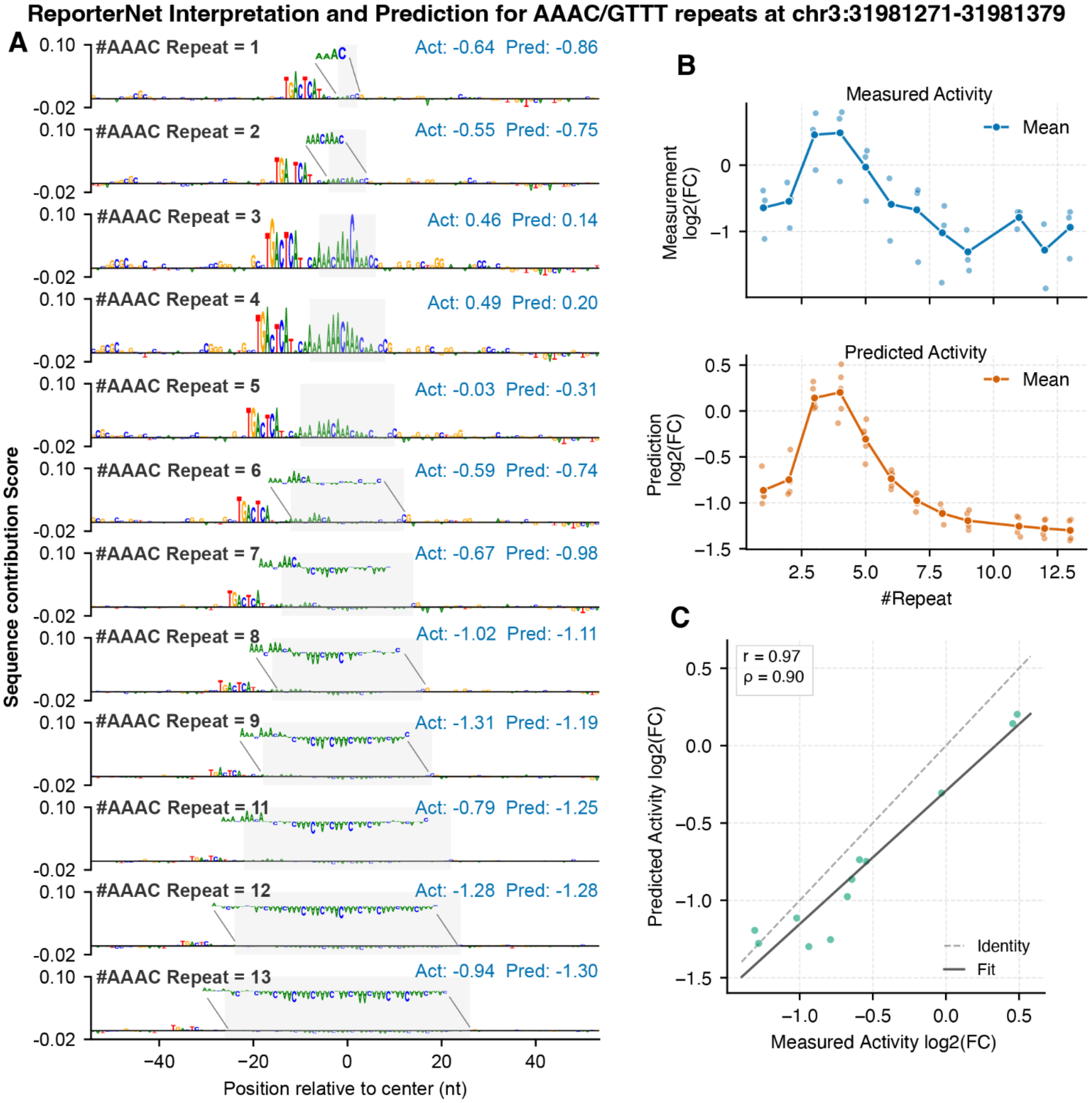


**Supplemental Figure S16. ReporterNet predictions and sequence contributions for AAAC/GTTT repeats at chr3:31981271–31981379 (hg38).**

**(a)** Base-resolution contribution scores across repeat lengths from ReporterNet trained by transfer learning.

**(b)** Measured reporter activity (top) and ReporterNet predictions (bottom) across repeat lengths. Points show experimental replicates or predictions from individual folds; lines show means. **(c)** Mean predicted versus mean measured activity, with Pearson and Spearman correlations, an identity line ($y = x$), and a fitted linear regression line.

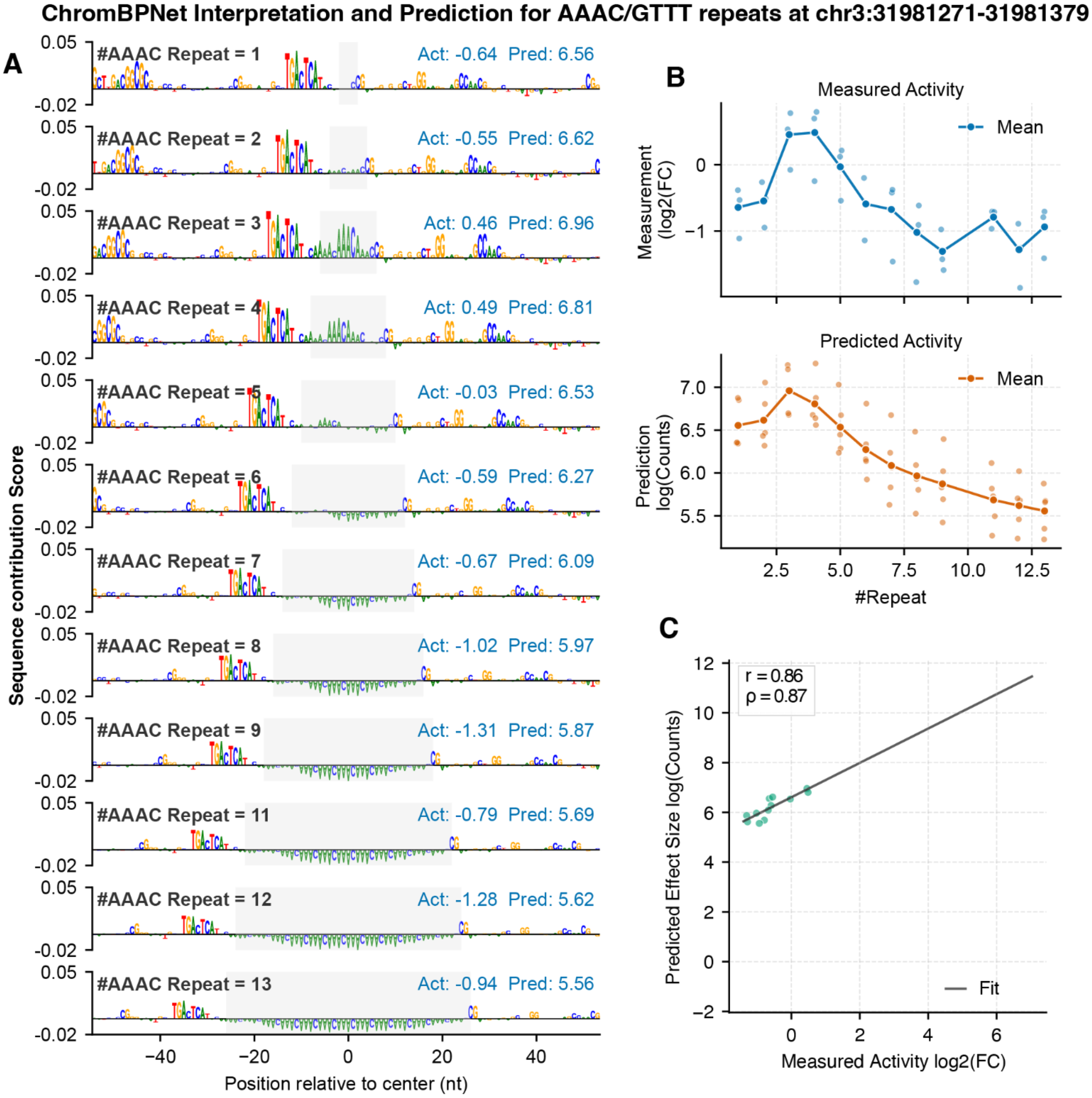


**Supplemental Figure S17. ChromBPNet predictions and sequence contributions for AAAC/GTTT repeats at chr3:31981271–31981379.**
**(a)** Base-resolution contribution scores across repeat lengths from ChromBPNet trained on ATAC-seq. **(b)** Measured reporter activity ($\log_2$(RNA/DNA), top) and ChromBPNet predictions (bias-corrected predicted log counts, bottom) across repeat lengths. Points show experimental replicates or predictions from individual folds; lines show means. **(c)** Mean predicted accessibility (bias-corrected natural-log read counts from the ChromBPNet count head) versus mean measured reporter activity ($\log_2$(RNA/DNA)), with Pearson r, Spearman ρ, and a fitted linear regression line (an identity line is omitted because the two axes represent uncalibrated quantities in different units).
